# Brain-intrinsic innate inflammation engages glia but spares neuronal excitability

**DOI:** 10.64898/2026.12.09.772537

**Authors:** Teresa J. S. Steyn, Anja de Lange, Amalia N. Awala, Sagel Kundieko, Sasha Tinelli, Hayley Marais, Jessica Kanyemba, Alison Gifford, Ubuntu Hlatshwayo, Joshua S. Selfe, Christina Steyn, Emily R. Higgitt, Muki S. Shey, Nai-Jen Hsu, Muazzam Jacobs, Christopher G. Dulla, Dorit Hockman, Rachael Dangarembizi, Joseph V. Raimondo

**Affiliations:** Division of Cell Biology, Department of Human Biology, University of Cape Town, Cape Town, South Africa; Neuroscience Institute, University of Cape Town, Cape Town, South Africa; Division of Physiological Sciences, Department of Human Biology, University of Cape Town, Cape Town, South Africa; Centre for Infectious Disease Research in Africa (CIDRI-Africa), Institute of Infectious Disease and Molecular Medicine, University of Cape Town, Cape Town, South Africa; Department of Medicine, University of Cape Town, Cape Town, South Africa; Division of Immunology, Department of Pathology, University of Cape Town, Cape Town, South Africa; Department of Neuroscience, Tufts University School of Medicine, Boston, MA, USA

**Keywords:** Neuroinflammation, Lipopolysaccharide, Single-nucleus RNA sequencing, Organotypic hippocampal slice culture, Astrocytes, Microglia, Neuronal excitability, Interferon-γ, Seizures

## Abstract

Inflammation is widely held to promote seizures, but in vivo the brain’s own innate immune response is intertwined with signals from the circulation, so whether this response can alter neuronal excitability by itself is unknown. Here we isolated this intrinsic response in mouse hippocampal slice cultures, which retain their resident glia but lack blood flow and circulating immune cells, by exposing them to lipopolysaccharide (LPS). Single-nucleus RNA sequencing revealed a robust response with a prominent interferon signature, concentrated in astrocytes and microglia, which accounted for 94% of differentially expressed genes. Neurons, by contrast, mounted only a restricted response, with almost no detectable change in the genes that govern their excitability. They carried few receptors for LPS or for the inflammatory mediators it released, and registered the interferon arm of the response but not its NF-κB arm. Patch-clamp and field-potential recordings revealed no detectable effect on the intrinsic properties of pyramidal neurons or on network excitability. Adding interferon-γ, a signal from peripheral immune cells that this response lacked, was by contrast sufficient to depress excitatory and inhibitory synaptic transmission. Neuronal function is therefore spared by the brain’s intrinsic innate response, but altered by signals from outside it.

## Background

The brain has long been regarded as an immune-privileged organ, since foreign tissue grafted into its parenchyma is rejected less readily than at peripheral sites [1]. This privilege is now understood to be relative, compartmentalised and actively maintained rather than absolute [2, 3], and it restrains leukocyte recruitment and adaptive immunity far more than the innate activation of resident glia. Lipopolysaccharide (LPS), the endotoxin of Gram-negative bacteria, activates microglia when injected into the brain parenchyma, with little of the early leukocyte influx it provokes elsewhere [4], and innate responses carried by microglia and astrocytes are common within the central nervous system and largely uncoupled from adaptive immunity [5]. The brain therefore mounts an innate inflammatory response of its own.

Whether this response alters neuronal function is an important question, not least because inflammation is widely held to promote seizures. Inflammatory mediators contribute both to individual seizures and to the development of epilepsy, whilst seizures in turn provoke inflammation [6], and signalling through the interleukin-1 (IL-1) receptor and Toll-like receptor 4 (TLR4), the receptor that LPS engages, has been implicated in drug-resistant epilepsy in particular [7]. LPS applied to the rat cortex in vivo, for example, tripled the amplitude of evoked field potentials and elicited epileptiform discharges, effects prevented by blocking IL-1 receptors [8], and the IL-1 receptor antagonist anakinra controlled super-refractory status epilepticus in a child with febrile infection-related epilepsy syndrome [9].

However, the relationship between inflammation and excitability is less straightforward than this consensus implies. Its direction of effect depends on the mediator and its receptor: tumour necrosis factor-α (TNFα), for example, can inhibit seizures through p75 receptors [10], and LPS injected into the hippocampus of adult rats suppressed kindled seizures [11]. Microglia themselves act as a brake on neuronal activity, and their ablation leads to seizures [12]. Moreover, much of the evidence that inflammation promotes seizures comes from settings in which resident brain cells act together with circulating leukocytes and blood-borne mediators, as when leukocytes adhering to the cerebral vasculature contribute to seizures and epileptogenesis [13]. In vivo, these contributions are difficult to disentangle, so whether the brain’s intrinsic innate response is, by itself, sufficient to alter neuronal excitability remains an open question.

Organotypic hippocampal slice cultures offer a way to isolate this intrinsic response. They preserve the cytoarchitecture of the hippocampus and its resident glia but lack blood flow, a functional blood–brain barrier and circulating or adaptive immune cells [14–16], and their microglia respond to LPS much as they do in vivo [17]; we have previously used such cultures to study neuroimmune responses to brain pathogens [18, 19]. In these cultures, LPS alone made microglia reactive yet only moderately altered neuronal excitability, whereas neuronal dysfunction and death required the addition of interferon-γ (IFN-γ), which in vivo is supplied by peripheral immune cells [20].

Here we combined single-nucleus RNA sequencing, in situ hybridisation and electrophysiology to determine how each hippocampal cell type responds to isolated innate inflammation, and whether neuronal excitability changes as a result. A low concentration of LPS (10 ng/ml for 24 hours) evoked a robust release of cytokines and chemokines and a transcriptional response concentrated in astrocytes and microglia, with a prominent interferon signature, without altering the cellular composition of the slices. Neurons mounted only a restricted response, with almost no detectable change in the genes that govern their excitability, and whole-cell patch-clamp and field-potential recordings revealed no detectable effect on the intrinsic properties of pyramidal neurons or the overall excitability of the hippocampal network. Supplying IFN-γ, which this response lacked, was by contrast sufficient to depress both excitatory and inhibitory synaptic transmission onto pyramidal neurons. Over the short term, the brain’s intrinsic innate response is therefore not, by itself, sufficient to alter neuronal and circuit excitability.

## Methods

### Animals and ethics

All procedures were approved by the Animal Ethics Committee of the Faculty of Health Sciences, University of Cape Town (protocol approvals 018/010, 021/026 and 025/012), and all experiments were performed in accordance with the approved protocols and the South African National Standard for the care and use of animals for scientific purposes (SANS 10386). C57BL/6 mouse pups of both sexes were killed at postnatal day 7 (P7; P7–9 for the cytokine time course and dose–response, and P6–9 for the add-back experiment) by cervical dislocation followed by decapitation.

### Slice cultures and treatments

Organotypic hippocampal slice cultures were prepared as described [14]. Hippocampi were dissected and placed immediately in cold (4 °C) dissection medium: Earle’s balanced salt solution (EBSS; 24010043, Thermo Fisher Scientific) with 6.1 g/l HEPES (H3375, Sigma-Aldrich), 6.6 g/l D-(+)-glucose (G5767, Sigma-Aldrich) and 2.5 ml of 1 M sodium hydroxide (Sigma-Aldrich) per 500 ml. They were cut into 350 µm slices on a McIlwain tissue chopper (Mickle), rinsed in fresh dissection medium and plated on Millicell-CM membrane inserts (0.4 µm pores) in six-well plates: two or three slices per insert for electrophysiology and immunostaining, and six for cytokine measurements, snRNA-seq and the cell-death staining of the add-back experiment (two per insert for its recordings). The slices were cultured in 1.2 ml of growth medium, containing 50% (vol/vol) minimum essential medium with HEPES and GlutaMAX (42360024, Thermo Fisher Scientific), 23% (vol/vol) EBSS, 25% (vol/vol) heat-inactivated horse serum (S165H-500, Celtic Molecular Diagnostics), 2% (vol/vol) B27 (17504044, Thermo Fisher Scientific) and 6.5 g/l D-(+)-glucose, at 35–37 °C and 5% CO₂ in a humidified incubator, and the growth medium was changed every 2–3 days.

On day 6 in vitro, the medium was replaced with growth medium containing 10 ng/ml lipopolysaccharide (LPS; *Escherichia coli* O127:B8, Sigma-Aldrich) or growth medium alone (control), and slices and media were collected 24 h later. The release of IL-6 and TNFα evoked by slicing had subsided by days 2–3 in vitro, well before treatment began, and 10 ng/ml was the lowest concentration that significantly increased the release of both (Additional file 1). This protocol was used in every experiment except the add-back experiment, in which growth medium containing LPS (10 µg/ml) alone or together with IFN-γ (100 ng/ml), NMDA (5 µM) with 4-aminopyridine (4-AP; 100 µM) as an excitotoxic positive control, or growth medium alone was applied from day 5 in vitro for 72 h.

### Cytokine measurements

IL-6, TNFα, IL-1β and, in the add-back experiment, IL-10 were measured in the culture medium by enzyme-linked immunosorbent assays (ELISAs) prepared in-house with antibody pairs and recombinant standards from R&D Systems (IL-6: MAB406, BAF406 and 406-ML; TNFα: AF-410-NA, BAF410 and 410-ML; IL-1β: MAB401, BAF401 and 401-ML), as described in our published protocol [21]. For Additional file 1, culture medium was sampled on days 1–6 in vitro, and 24 h after treatment from day 6 with 10–10⁴ ng/ml LPS, from slices of P7–9 mice cultured six per insert. In the ELISAs of the add-back experiment, readings below the lowest standard were set to that standard.

For Fig. 1b, media collected 24 h after treatment were assayed with a 15-analyte mouse magnetic bead panel on a Bio-Plex system (Bio-Rad): the Luminex Discovery Assay mouse premixed multi-analyte kit (R&D Systems, LXSAMSM; lot L146862), with concentrations interpolated from five-parameter logistic standard curves. Nine of the 15 analytes are shown in Fig. 1b (IL-6, TNFα, CCL2, CCL7, CXCL1, CXCL2, CCL5, CXCL10 and TIMP-1) and three in Additional file 1c (MMP-3 and the soluble TNF receptors I and II); the remaining three, IL-1α, IL-1β and IFN-γ, were below the lower limit of quantification (LLOQ) in every sample and are shown in Additional file 1c. Values below the LLOQ were set to half the LLOQ, corrected for the 1:2 dilution, and values extrapolated beyond the standards were retained, including the readings of TIMP-1 and MMP-3 after LPS that lay above the highest standard. The LLOQs, in sample units after correction for the 1:2 dilution, were: IL-6, 60.7 pg/ml; TNFα, 4.9 pg/ml; CCL5, 140 pg/ml; soluble TNF receptor II, 88 pg/ml; IL-1α, 59 pg/ml; IL-1β, 463 pg/ml; and IFN-γ, 27 pg/ml. The 17 control and 17 LPS samples came from 7 and 6 culture dates between February 2021 and October 2022.

**Fig. 1.**
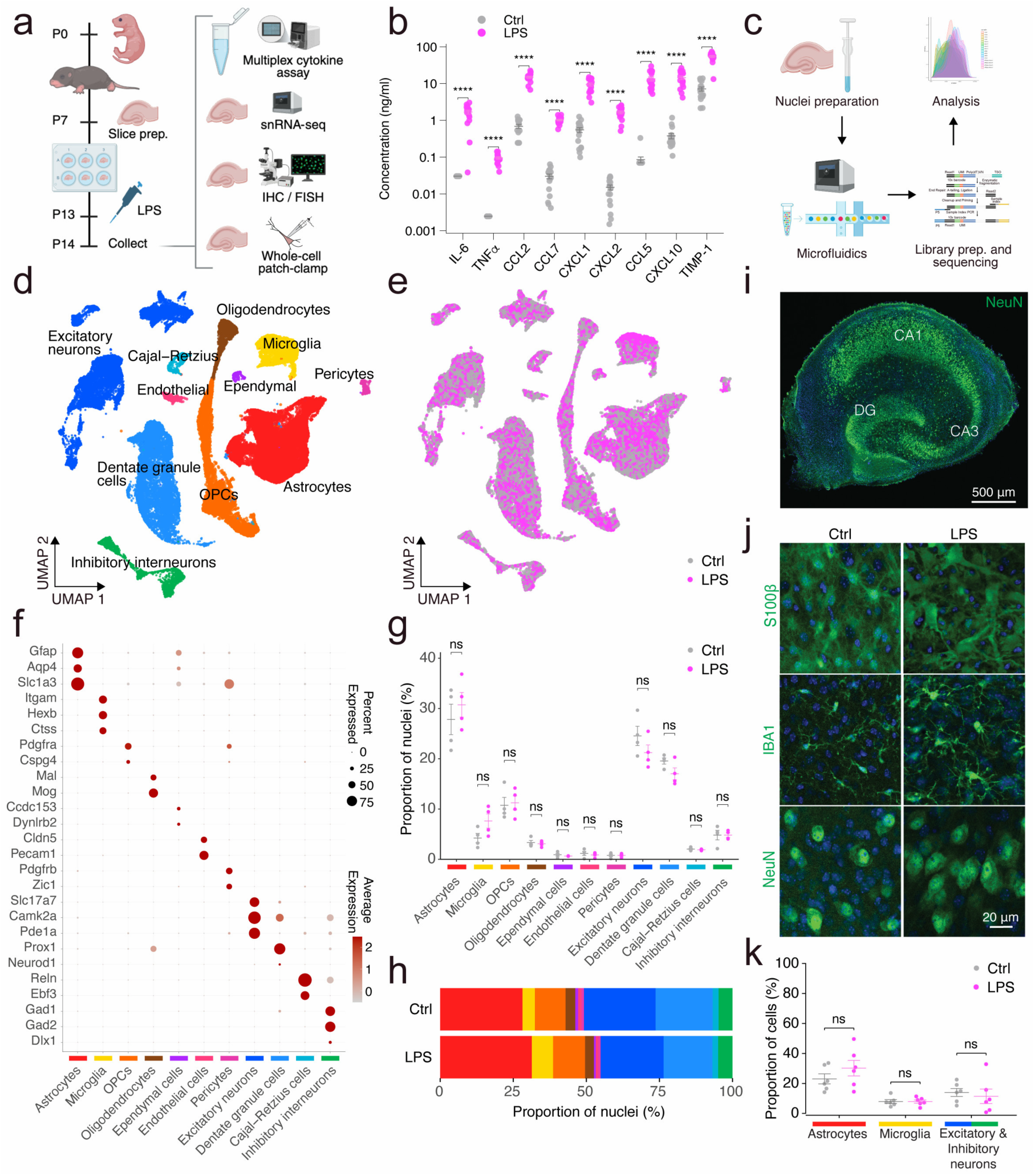
LPS evokes innate inflammation in hippocampal organotypic slices without altering cell-type composition. **a** Experimental timeline. Slices prepared at postnatal day (P) 7 were treated with control medium or LPS (10 ng/ml) for 24 h from P13 (6 days in vitro, DIV 6) and harvested at P14 (DIV 7) for multiplex assays, snRNA-seq, immunohistochemistry (IHC) or RNA fluorescence in situ hybridisation (FISH), and patch-clamp recordings. **b** Concentrations of IL-6, TNFα, CCL2, CCL7, CXCL1, CXCL2, CCL5, CXCL10 and TIMP-1 in culture medium from control (grey) and LPS-treated (magenta) slices. Points are samples (n = 17 per condition); lines show mean ± SEM. Values below the lower limit of quantification (LLOQ) are plotted at half the LLOQ, and extrapolated values are kept. ****P < 0.0001, two-sided Wilcoxon rank-sum tests with Holm correction across 12 analytes. **c** snRNA-seq workflow. **d, e** UMAP of 53,978 nuclei from four control and four LPS libraries, coloured by cell type (d) or condition (e). **f** Expression of marker genes across cell types in the control and LPS libraries. Dot size, percentage of nuclei expressing each gene; colour, average expression, scaled per gene. **g** Percentage of nuclei assigned to each cell type in each library (n = 4 libraries per condition); lines show mean ± SEM. ns, not significant (P = 1), Welch’s t tests with Bonferroni correction. **h** Cell-type composition of all control and all LPS nuclei, pooled across libraries. **i** Hippocampal organotypic slice immunostained for NeuN (green) and counterstained with Hoechst (blue), showing CA1, CA3 and the dentate gyrus (DG). Scale bar, 500 µm. **j** Immunostaining for S100β (astrocytes), IBA1 (microglia) and NeuN (neurons) in control and LPS-treated slices. Scale bar, 20 µm. **k** Percentage of Hoechst-labelled cells that were S100β⁺, IBA1⁺ or NeuN⁺, counted in CA3 10 µm below the slice surface. Points are regions (n = 6 from 3 slices per condition); lines show mean ± SEM. ns, not significant (P ≥ 0.48), two-sided Mann–Whitney tests.

### Single-nucleus RNA sequencing

Each library pooled 36 slices from one treatment group, taken from 3–9 animals across 2–3 litters, and four control and four LPS libraries were prepared as independent biological replicates. The pooled slices were frozen at −80 °C, and nuclei were isolated at 4 °C. The slices were homogenised in 200 µl of Nuclei EZ lysis buffer (Nuclei EZ Prep, NUC-101, Sigma-Aldrich) with a size 17 micro tissue grinder (100–120 strokes); a further 200 µl of lysis buffer was added for 10 min on ice, and nuclei were pelleted at 500 g for 5 min. The pellet was lysed again in 200 µl of lysis buffer for 10 min and centrifuged as before, and the nuclei were resuspended in nuclear suspension buffer (PBS with 1% bovine serum albumin and 0.1% RNase inhibitor), made up to 1 ml, passed through a 40 µm cell strainer and counted on a haemocytometer with trypan blue or DAPI.

Libraries were prepared with the Chromium Next GEM Single Cell 3′ v3.1 kit (10x Genomics), targeting 10,000 nuclei at first and 6,000 later to increase the sequencing depth per nucleus, and sequenced on an Illumina NovaSeq 6000 (one control library on an Illumina HiSeq X), alongside libraries from parallel studies of other treatments of the same cultures and of acute slices, in eight library-preparation batches; the libraries of the parallel studies are not presented here. Because the number of nuclei captured varied between libraries, the depth of sequencing per nucleus also varied: two of the LPS libraries received about 27,000 and 37,000 reads per nucleus, compared with 12,000–21,000 for the control libraries (Cell Ranger).

### snRNA-seq processing and annotation

Reads were aligned to the 10x Genomics mouse reference (mm10-2020-A), counting intronic reads, with Cell Ranger 7.2.0 [22], and processing was run on the University of Cape Town’s high-performance computing cluster. Ambient RNA was removed with CellBender 0.3.0 [23] (`remove-background`, with the expected number of cells from Cell Ranger, a low-count threshold of 100, 150 epochs and a false-positive rate of 0.01). Doublets were identified with two tools, to improve sensitivity and specificity: Scrublet 0.2.3 [24], with the threshold set for each library from its simulated doublet distribution, and DoubletFinder 2.0.3 [25], with an estimated homotypic doublet rate of 10%. Nuclei called doublets by either tool were excluded, and nuclei were retained if they had at least 500 unique molecular identifiers (UMIs) and 250 detected genes, more than 0.80 log10 genes per UMI and a mitochondrial read fraction below 0.20; mitochondrial genes were then removed.

The 21 libraries of this and the parallel studies were normalised individually with SCTransform [26], regressing out the mitochondrial fraction, and integrated with Seurat’s anchor-based method [27] (Seurat 4.3.0 in R 4.2.0) using 3,000 integration features; the nearest-neighbour graph, the clusters and the uniform manifold approximation and projection (UMAP) were computed from dimensions 1–40. Labels were transferred from the Allen Brain Map mouse hippocampal formation reference [28] with Seurat’s FindTransferAnchors and TransferData functions on log-normalised data, and clusters (resolution 1) were assigned to 11 cell types on the basis of these labels and canonical marker genes (Fig. 1f). Two clusters with mixed markers, of microglia and oligodendrocyte precursor cells (OPCs) and of dentate granule cells and microglia, were removed. We also removed nuclei in which the fraction of counts from ambient-marker genes, identified in each library from clusters of barcodes dominated by empty droplets [29], was higher after CellBender than before. Of 132,512 annotated nuclei, 129,562 remained, and the 53,978 of these from the control (27,488) and LPS (26,490) libraries were analysed. We integrated all 21 libraries, rather than only the eight analysed here, so that clustering and cell-type assignment drew on more nuclei. All figures show only the nuclei of the eight.

### Differential expression

For each cell type, differential expression between LPS-treated and control nuclei was tested with DESeq2’s Wald test [30] on pseudobulk counts, the CellBender-corrected counts of all nuclei of that type summed per library. The model, `∼ batch + group_id`, included 18 libraries: the control and LPS libraries and those of the parallel studies’ treatments of the same cultures, which shared their library-preparation batches and so allowed the batch term to be estimated; only the three libraries of acute slices, a different preparation from the cultures, were left out. A gene was tested in a cell type if it was detected in at least 0.5% of that type’s nuclei in one condition and at least 0.01% in both, and had at least 10 counts in at least 4 of the 8 control and LPS libraries, a requirement that removes genes detected in only a handful of nuclei of small populations, whose fold changes are unreliable.

Because a gene is detected in more nuclei of a more deeply sequenced library whether or not its expression has changed, these criteria were applied after matching sequencing depth between conditions. Within each cell type, the libraries of the more deeply sequenced condition were down-sampled by binomial thinning of their counts (each count kept with a probability equal to the ratio of the target depth to the library’s), so that the two conditions had the same mean depth (the median number of UMIs per nucleus of each library, weighted by its number of nuclei), and the gene filters were applied to the percentages and counts expected after down-sampling. DESeq2’s normalisation already accounts for differences in library depth, so the test itself used the full counts. Genes with a Benjamini–Hochberg-adjusted P [31] below 0.05 were considered differentially expressed, without a fold-change threshold, and fold changes are reported without shrinkage. To test all nuclei together (Figs. 4d and 6d), the counts of every nucleus of the 11 cell types were summed per library, as in a bulk measurement, and analysed in the same way. We used DESeq2 1.42.1 in R 4.3.1 [32]; complete results are in Additional file 2.

### Gene set enrichment

To determine which arms of the innate immune response LPS engaged in astrocytes and microglia (Figs. 3b and 5b), genes ranked by DESeq2’s Wald statistic were tested for enrichment of curated gene sets of two kinds. Six functional modules came from the mouse collections of MSigDB 2026.1 [33, 34], retrieved with msigdbr 26.1.1: the Hallmark sets for the interferon-α response, the interferon-γ response, TNFα signalling via NF-κB, IL-6/JAK/STAT3 signalling and complement, and the Gene Ontology set for antigen processing and presentation of peptide antigen via MHC class I (GO:0002474). Published signatures of glial states were taken from the original figures and supplementary tables. For astrocytes, these were the pan-reactive, A1-specific and A2-specific genes of Liddelow et al. (Extended Data Fig. 12a) [35] and the genes of the interferon-responsive astrocytes of Hasel et al. (Fig. 2c, cluster 8) [36]. For microglia, they were the microglia-enriched genes of Butovsky et al. (Fig. 1f) [37], the genes induced and those repressed in microglia by systemic LPS in Sousa et al. (Dataset EV1; false discovery rate < 0.05 and a change of at least 2-fold) [38], the genes up-regulated in disease-associated microglia in Keren-Shaul et al. (Table S3; false discovery rate < 0.05 and at least 2-fold) [39] and the genes up-regulated in the interferon-response microglia (cluster OA3) of Hammond et al. (Table S1; fold change > 1 and adjusted P < 0.05) [40]. Published symbols were matched to our reference directly, through org.Mm.eg.db for genes renamed since publication, or by hand for five symbols that were misprinted or written in a figure’s own notation; genes absent from our reference were dropped.

**Fig. 2.**
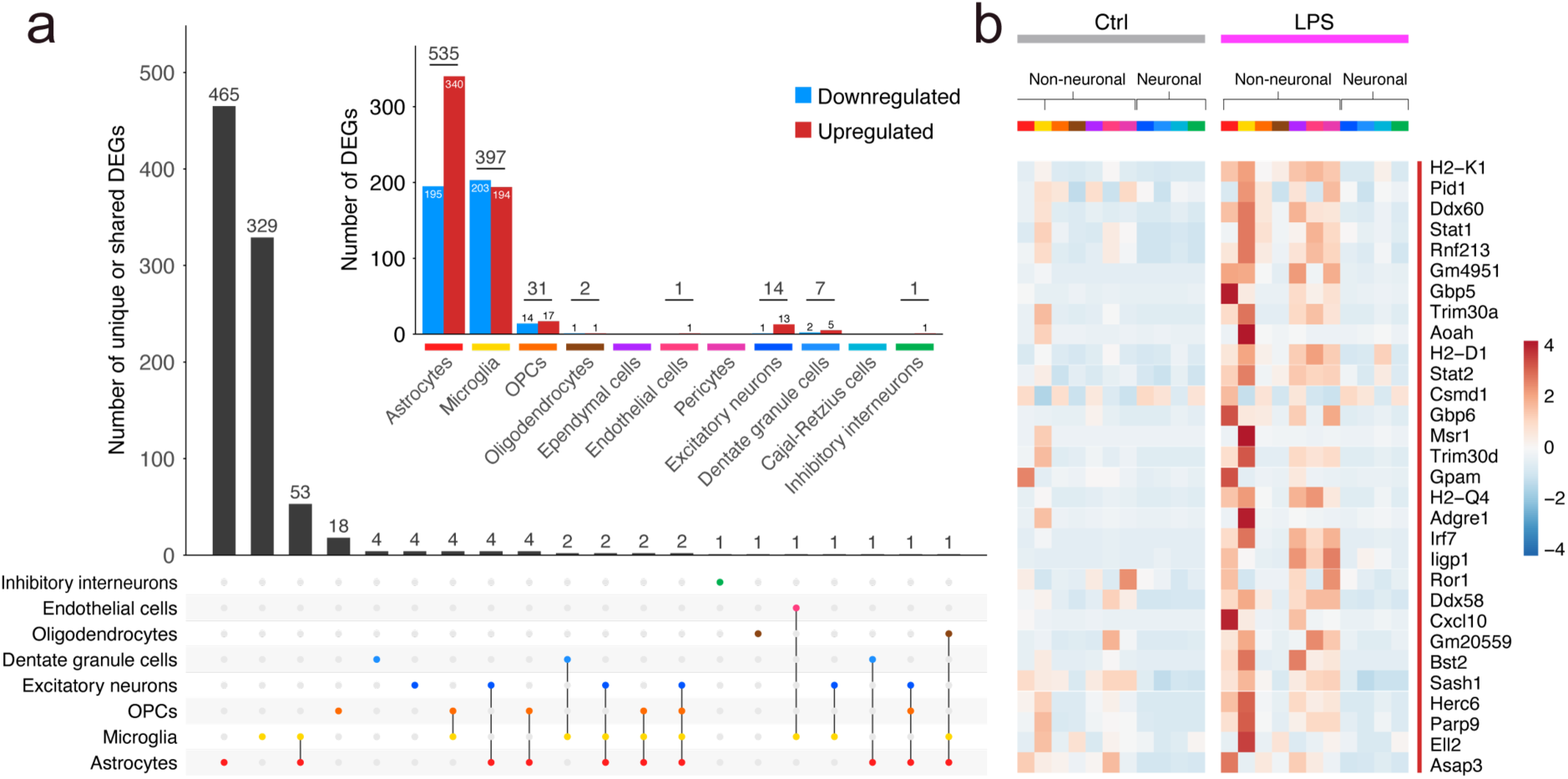
LPS evokes a transcriptional response concentrated in astrocytes and microglia. **a** Genes differentially expressed (DEGs) between LPS-treated and control slices in each cell type. Main panel: UpSet plot of the number of DEGs unique to one cell type or shared by the cell types marked below; ependymal cells, pericytes and Cajal–Retzius cells had no DEGs and are omitted. Inset: number of down-regulated (blue) and up-regulated (red) DEGs per cell type, with totals above. DEGs were identified for each cell type by pseudobulk analysis with DESeq2 (n = 4 libraries per condition, each pooling 36 slices; genes passing the expression filters; model including library-preparation batch; Benjamini–Hochberg adjusted P < 0.05; see Methods). **b** Expression of the 30 most significant up-regulated DEGs, across all cell types, in control and LPS-treated nuclei of each cell type. Values are the average expression of each gene in each cell type and condition, scaled across columns (z-score); genes are ordered by adjusted P. Column colours denote condition and cell type, as in Fig. 1.

**Fig. 3.**
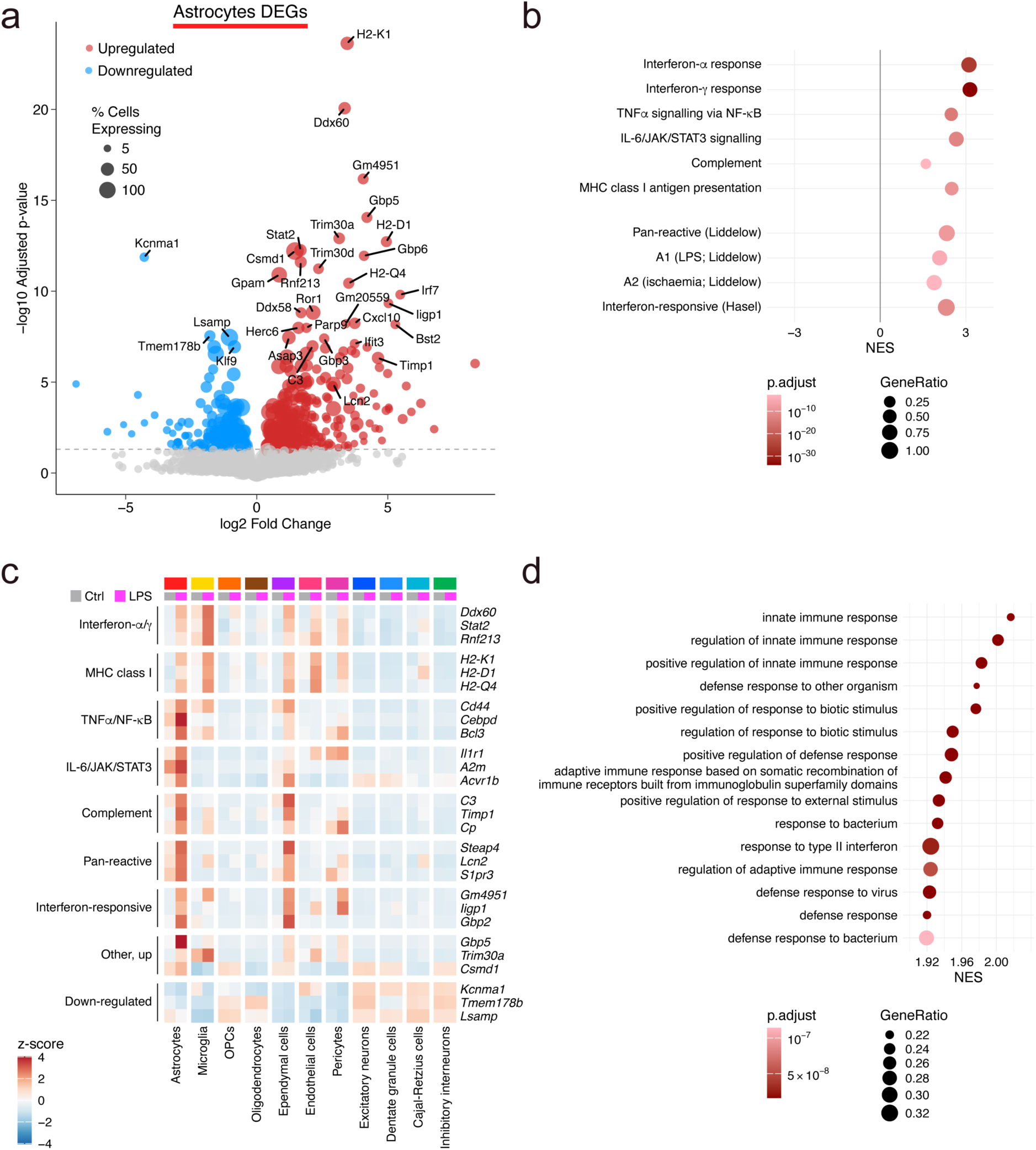
LPS induces interferon and NF-κB programmes in astrocytes. **a** Volcano plot of the pseudobulk DESeq2 comparison of LPS-treated and control astrocytes (n = 4 libraries per condition). Each point is a gene with an adjusted P; up-regulated (red) and down-regulated (blue) DEGs have Benjamini–Hochberg adjusted P < 0.05 (dashed line), and other genes are grey. Point size shows the percentage of astrocyte nuclei in which the gene was detected, in the condition in which it is higher, after matching sequencing depth between conditions. The 30 most significant DEGs are labelled, together with *Timp1* and *Lcn2*. **b** Enrichment of functional modules (top: MSigDB Hallmark sets and the Gene Ontology set for MHC class I antigen presentation) and of published reactive-astrocyte signatures (bottom) [35, 36] among all tested genes, ranked by the DESeq2 Wald statistic. NES, normalised enrichment score. Point size: fraction of the set’s genes in the leading edge (GeneRatio). Colour: adjusted P. **c** Expression of the astrocyte DEGs behind b in control (grey) and LPS-treated (magenta) nuclei of each cell type: the three most significant up-regulated DEGs of each module (the two interferon Hallmarks combined), of the pan-reactive and interferon-responsive astrocyte genes and of genes in none of these sets (“Other, up”), and the three most significant down-regulated DEGs. Each gene appears once, under the first group containing it. Values are average expression, scaled across columns (z-score). **d** Gene Ontology Biological Process terms enriched among genes up-regulated in astrocytes. In this gene set enrichment analysis, all genes with an adjusted P were ranked by the sign of the log2 fold change multiplied by −log10 adjusted P, so NES values are not comparable with those in b. The 15 terms with the highest NES are shown; terms with identical gene sets are shown once. Point size and colour as in b.

The multilevel method of fgsea [41] was run on sets of 5–1,000 ranked genes, with 10,000 permutations for the initial estimate and a fixed random seed, and with Benjamini–Hochberg adjustment across the sets shown. As a check that does not rely on permutations, each set was also tested with the cameraPR function of limma [42, 43] on the same Wald statistics, which gave the same direction of enrichment for every set. GeneRatio is the fraction of a set’s ranked genes in its leading edge. We used fgsea 1.28.0 and limma 3.58.0 in R 4.3.1. For the heatmaps of Figs. 3c and 5c, each DEG was assigned to the first group of rows (a module or published signature), in the order shown, whose gene sets contained it, and otherwise to a final group of the remaining up- or down-regulated DEGs; the three most significant DEGs of each group are shown.

Gene Ontology Biological Process terms (org.Mm.eg.db) were tested by gene set enrichment analysis [44] with the gseGO function of clusterProfiler [45] (Figs. 3d and 5d). All tested genes with an adjusted P were ranked by sign(log2 fold change) × −log10(adjusted P), and gene sets of 10–1,000 genes were tested with 10,000 permutations and a fixed random seed, with Benjamini–Hochberg adjustment. Terms whose gene sets were identical among the ranked genes have identical statistics, and each such group is shown once, under its lowest GO identifier. We used clusterProfiler 4.10.1, DOSE 3.28.2, fgsea 1.28.0 and org.Mm.eg.db 3.18.0 in R 4.3.1. The results for every module and signature, and for every term with an adjusted P below 0.05, are given in Additional file 3, together with the genes of each module and signature as published and as matched.

### Expression summaries and excitability genes

Percentages of nuclei in which a gene was detected are compared between conditions after the same depth matching, as the values expected under down-sampling, whereas percentages within one condition are given as measured. In feature and violin plots, expression is the log-normalised value of each nucleus in Seurat’s RNA assay, after the more deeply sequenced condition’s libraries had been down-sampled as above (one binomial thinning with a fixed random seed). In violin plots, large points mark library means, and in Figs. 4d–e and 6d–e each nucleus is also shown as a small dot. Heatmaps show average expression, computed with Seurat’s AverageExpression function and z-scored across cell types and conditions.

To examine the genes that govern neuronal excitability, we searched gene descriptions for terms denoting ion channels, transporters and neurotransmitter receptors (for example “voltage”, “potassium”, “chloride”, “glutamate”, “GABA” and “cholinergic”) and added 12 genes by hand. Because keyword matching also captures genes whose names merely contain one of these terms, each of the resulting 536 genes was then reviewed against a single rule: a gene was retained only if its product is an ion channel, a transporter or a receptor, or an auxiliary subunit of one. This removed 129 genes, among them metabolic enzymes, neuropeptides, antisense transcripts and proteins named after a channel or receptor with which they interact, and left 407 (Additional file 4 lists every gene, with the reason for each removal). Each retained gene was counted as tested in a neuronal type if it passed the gene filters of the differential expression analysis, and for each we computed the 95% confidence interval of the log2 fold change (±1.96 standard errors of DESeq2’s Wald test) in each neuronal type in which it was tested. Fig. 7e shows the 40 genes of the main families (voltage-gated Na⁺, K⁺, Ca²⁺ and HCN channels, and glutamate and GABA receptors) tested in all four neuronal types with the highest mean detection, together with *Slc12a5* (KCC2) and *Slc12a2* (NKCC1); expression there is the average z-scored across the eight combinations of neuronal type and condition.

### Sensing and signalling activity

To examine which cell types could sense LPS and the mediators it induced (Fig. 7f), we compared the expression of the LPS receptor complex (*Tlr4*, *Cd14* and *Ly96*, which encodes MD-2), of the TRP channels through which LPS acts on peripheral sensory neurons (*Trpa1*, *Trpv1* and *Trpv4*), of the eight mediators raised in the medium (Fig. 1b), of IL-1β, and of the receptors of each. The receptors were taken without selection by us: every interaction whose source was one of these nine ligands, IFN-γ or IFN-β was retrieved from the OmniPath web service [46], and those curated by the IUPHAR/BPS Guide to PHARMACOLOGY [47] were kept, with complexes split into their subunits; the human gene names were translated to their mouse orthologues with babelgene, keeping orthologues supported by at least three databases. The detection and pseudobulk expression of each gene were compared across cell types and conditions. Pseudobulk expression in counts per 10,000 (CP10k) is the gene’s counts in all nuclei of a cell type in a library, divided by all of their counts and multiplied by 10,000, and averaged over the four libraries; as a proportion of each library’s counts, it is not biased by sequencing depth. Counts were recovered exactly from the log-normalised values as round((e^x − 1) × UMIs of the nucleus / 10,000). To gauge how often ambient RNA alone leads to detection, we also computed how often the markers used to identify the seven non-neuronal cell types (Fig. 1f) were detected in neuronal nuclei.

To ask which signalling pathways and transcription factors LPS engaged in each cell type (Fig. 7g), we inferred their activity from the coordinated change of their target genes. The univariate linear model of decoupleR [48], applied to the Wald statistics of all tested genes, regresses the statistics on the weights of a pathway’s or factor’s targets and reports the t-value of the slope as the activity score. Pathways were scored with PROGENy’s mouse model (the 500 most responsive genes of each of 14 pathways) [49], and transcription factors with the regulons of CollecTRI [50], retrieved from OmniPath, processed as by decoupleR’s get_collectri function (with the NF-κB and AP-1 complexes treated as single factors) and translated to mouse as above. The factors were chosen before the analysis: the interferon-activated STAT1, STAT2, IRF1, IRF7 and IRF9; STAT3; the NF-κB subunits RELA, NFKB1 and RELB and the NF-κB complex; C/EBPβ and C/EBPδ; and JUN, FOS and the AP-1 complex. A pathway or factor with fewer than five targets among a cell type’s tested genes was not scored, and P values were adjusted by the Benjamini–Hochberg method across all pathways, factors and cell types. Because scores grow with the number of genes tested, we read them for direction and significance, and compare their sizes only within a cell type. We used decoupleR 2.8.0, progeny 1.24.0 and babelgene 22.9 in R 4.3.1. Source data for Fig. 7f and g are given in Additional file 2.

### Immunohistochemistry

Slices were fixed in 4% paraformaldehyde for 20 min at 4 °C, permeabilised with 0.3% Triton X-100 in PBS (three times for 10 min) and blocked for 4 h in PBS containing 5% bovine serum albumin and 1% Triton X-100. They were incubated overnight at 4 °C with primary antibodies in blocking buffer: goat anti-IBA1 (1:250; Novus Biologicals, NB100-1028), rabbit anti-S100β (1:250; Abcam, ab52642) and mouse anti-NF-IL6 (C/EBPβ; 1:2,000; Santa Cruz Biotechnology, sc-7962), whose staining is not analysed here, or, in separate slices, rabbit anti-NeuN (1:250; Abcam, ab177487). After three 10 min washes, slices were incubated for 5 h at room temperature in the dark with secondary antibodies (1:250): donkey anti-goat Alexa Fluor 488 (Abcam, ab150129), donkey anti-rabbit Alexa Fluor 647 (Abcam, ab150075) and donkey anti-mouse Cy3 (Jackson ImmunoResearch, 715-165-150), or donkey anti-rabbit Alexa Fluor 488 (Abcam, ab150073) for NeuN. After three further washes, nuclei were stained with Hoechst (1:5,000; Thermo Fisher Scientific, 62249) for 15 min, and slices were washed in PBS for 10 min and mounted in Mowiol.

On a Zeiss LSM 880 confocal microscope, CA3 was located on a 20× tile scan of the Hoechst channel, and two regions per slice were imaged as 40× z-stacks through the slice (0.79 µm steps; 212.5 × 212.5 µm). Cells were counted in Fiji [51] with a custom macro (slice_cell_counter2), which segmented Hoechst-stained nuclei of 16–160 µm² (Huang threshold and watershed), in the optical section 10 µm below the slice surface, beneath the sheath of microglia that covers it; a nucleus was counted as marker-positive when more than 65% of its area was stained. Counts were made in 6 regions from 3 slices per condition, with 104–289 nuclei per region. Because regions from the same slice are not independent, slice means were also compared (Welch’s t tests), with the same conclusions.

### HCR FISH

*Timp1* and *Pid1* transcripts were detected by third-generation HCR FISH [52–54] with probe sets, amplifiers and buffers from Molecular Instruments, following the manufacturer’s protocol adapted for organotypic slices. In separate validation experiments, each target was labelled together with the astrocyte marker *Slc1a3* (amplifier B1-546) and the microglial marker *Itgam* (amplifier B2-488): *Timp1* with amplifier B5-647, in 4 control and 4 LPS-treated slices (two wells per condition, two slices per well), and *Pid1* with amplifier B4-647, in 6 control and 4 LPS-treated slices (three control and two LPS-treated wells, two slices per well).

Slices were fixed on pieces of their culture membrane in 4% paraformaldehyde in phosphate-buffered saline (PBS) for 30 min at room temperature, washed three times for 10 min in PBS, and stored in 70% ethanol at 4 °C for at least 12 h; they remained on the membrane until mounting. Slices were permeabilised in 8% sodium dodecyl sulfate in PBS for 10 min at room temperature and rinsed in 70% ethanol for 1 min. Hybridisation and amplification were carried out on glass slides (two slices per slide) under parafilm in a humidified chamber, and washes in multiwell plates. After pre-hybridisation in probe hybridisation buffer for 10 min at room temperature, slices were incubated overnight (12–16 h) at 37 °C in probe hybridisation buffer containing each probe set at 8 nM (100 µl per slide). Excess probe was removed at 37 °C with successive 15 min washes in probe wash buffer containing 25%, 50%, 75% and 100% 5× SSCT (5× saline–sodium citrate with 0.1% Tween 20), followed by 5 min in 5× SSCT at room temperature.

For amplification, slices were pre-incubated in amplification buffer for 30 min at room temperature. The h1 and h2 hairpins of each amplifier were snap-cooled separately (95 °C for 90 s, then 30 min at room temperature in the dark), combined in amplification buffer at 60 nM each, and applied overnight (12–16 h) at room temperature in the dark (100 µl per slide). Excess hairpin was removed with two 30 min washes and one 5 min wash in 5× SSCT, followed by 1 min in PBS. Nuclei were then stained with Hoechst (0.6 µM in PBS) for 20 min at room temperature in the dark. After a 5 min wash in PBS, slices were eased off the membrane onto glass slides with a fine paintbrush and mounted under coverslips in Mowiol.

Slices were imaged on a Zeiss LSM 980 laser-scanning microscope in confocal mode with a C-Apochromat 40×/1.2 W objective, with identical settings within each experiment. Six positions were imaged in each slice — around the dentate gyrus for *Timp1*, and in representative regions of CA3, CA1 and the dentate gyrus spanning all layers for *Pid1* — each as three optical sections 10 µm apart (512 × 512 pixels at 0.414 µm, 8 bit). Because slices were mounted either way up, either outer section could lie at a surface of the slice; all three sections were analysed.

Images were analysed in Fiji [51] with a custom macro (repository `pipeline/hcr_pid1/`). In each optical section, the macro segmented nuclei from the nuclear stain (Gaussian blur with σ = 3 pixels, Otsu threshold, morphological opening and watershed separation), retaining objects of 20–180 µm² with a circularity of 0.5–1.0, so as to define the region of each nucleus in which the markers and the target were measured. The median of each channel over the section was subtracted, and a nucleus was classified as an astrocyte if its mean *Slc1a3* signal exceeded a threshold (the mean plus 0.75 standard deviations of the background-subtracted section) whilst its *Itgam* signal did not, as microglial in the converse case, and otherwise as neither, with all parameters fixed before the conditions were compared. Nuclei positive for both markers (166 of 23,344 for *Pid1* and 169 of 12,626 for *Timp1*) were excluded from these classes but retained among all nuclei. Cell types were called on the nucleus itself, a choice made after comparing this with a 1.5 µm perinuclear rim, and all sections with the middle section alone; the increases in microglial *Pid1* and astrocytic *Timp1* were significant in all four combinations (GitHub repository, `pipeline/hcr_pid1/compare_settings.R`). The *Timp1* images were analysed with a command-line copy of the macro whose processing steps are unchanged, and which reproduces its output on a *Pid1* slice exactly.

The target was quantified as the mean background-subtracted fluorescence within each nucleus. For each slice, nuclei were pooled over the optical sections of each position, and the positions were averaged; the values of astrocytes and microglia were also expressed relative to those of nuclei of neither type in the same slice. The mean of the target channel over each whole image, taken without background subtraction, served as the closest analogue of a bulk measurement. Sections with fewer than 20 nuclei, those in which the stack lay outside the tissue or the nuclear stain was weak, were excluded (21 of 144 *Timp1* sections; none of the 180 *Pid1* sections). Example images (Figs. 4f and 6f) were chosen by criteria stated in the paper’s GitHub repository (`figures/fig4/fig4f_hcr_images.R`, `figures/fig6/fig6f_hcr_images.R`) and are displayed with the same linear range for each channel in both conditions.

### Whole-cell patch-clamp recordings

Slices were superfused at 28–32 °C with artificial cerebrospinal fluid (aCSF; in mM: 120 NaCl, 3 KCl, 1.2 NaH₂PO₄, 23 NaHCO₃, 11 D-glucose, 2 CaCl₂ and 2 MgCl₂; bubbled with 95% O₂ and 5% CO₂) in the chamber of an upright microscope (Zeiss Axioskop or Olympus BX51WI), and whole-cell recordings were made from pyramidal neurons in CA1 and CA3, identified by their position and morphology, with borosilicate pipettes (2–7 MΩ) filled with (in mM) 120 K-gluconate, 10 KCl, 10 HEPES, 4 Na₂ATP, 0.3 NaGTP and 10 Na₂-phosphocreatine (pH 7.29; 282 mOsm). Neurons with an access resistance above 30 MΩ or a resting membrane potential above −40 mV were excluded. The resting membrane potential was the median membrane potential over 30 s at zero current, excluding spikes. In voltage clamp at −60 mV, ten 1,000 ms steps from −80 to +10 mV, in 10 mV increments, gave membrane resistance, capacitance and access resistance, from exponential fits to the capacitive transients, and the maximum Na⁺ and K⁺ currents. In current clamp, 21 steps of 1,500 ms from −20 to +380 pA, in 20 pA increments, gave spike threshold and rheobase, from the first spike, and the maximum firing rate, the highest instantaneous rate in the first 500 ms of any step. Recordings were made with an Axoclamp 2B amplifier (Axon Instruments) and a PCIe-6341 digitiser (National Instruments), acquired with WinWCP 5.2.7 (Strathclyde Electrophysiology Software) and analysed with custom MATLAB R2020b functions. In total, 37 neurons (17 control, 20 LPS) were recorded on 22 and 26 September 2022; the slices and animals from which they came were not recorded, so n refers to neurons.

### Field potential recordings

Pairs of slices were perfused at 3 ml/min in an interface chamber with aCSF containing 1 mM MgCl₂ at 31.9–32.5 °C, and field potentials were recorded in CA1 with aCSF-filled glass electrodes through an AC-coupled amplifier (Model 1800, A-M Systems) and a PowerLab with LabChart Pro (ADInstruments), low-pass filtered at 140 Hz, or at 30–50 Hz where mains interference required it. After 10 min of baseline, slices were perfused with aCSF lacking MgCl₂ (0 Mg²⁺) for 60 min. Seizure-like events (SLEs), hypersynchronous discharges lasting at least 5 s, were identified by eye. For each slice we noted whether SLEs occurred during the baseline, measured the time from the start of 0 Mg²⁺ perfusion to the first SLE, and computed in MATLAB the 1–40 Hz power (Welch’s method [55]) 35–45 min after the start of 0 Mg²⁺ perfusion, relative to that of the baseline. Because both windows of a slice share a filter, the power ratio is unaffected by it, and higher frequencies were not analysed.

We recorded 14 control slices on 3 days and 19 LPS slices on 4 days (17–22 December 2022); the animals from which the slices came were not recorded, so n refers to slices. Slices with SLEs at baseline contribute only to that comparison. No values were excluded on the basis of their size. In one pair of slices recorded together, an electrical artefact began about 25 min into 0 Mg²⁺ perfusion, so their power ratios were excluded, as was the time to the first SLE of the control slice, whose scored first SLE was the onset of the artefact. One control slice developed no SLEs within 60 min and so has no time to the first SLE.

### Add-back experiment with IFN-γ

Slice cultures for the add-back experiment were prepared from C57BL/6 mice at P6–9. Whole-cell recordings were made from CA1 and CA3 pyramidal neurons in a submerged chamber, in the aCSF used for the patch-clamp recordings of Fig. 8, at 28–33 °C, with borosilicate pipettes (3–8 MΩ) filled with a Cs-based solution (in mM: 120 CsOH, 120 gluconic acid, 40 HEPES, 2 Na₂ATP, 0.3 NaGTP and 10 NaCl), an Axopatch 200B amplifier, a PCIe-6341 digitiser (National Instruments) and WinWCP, without synaptic blockers; currents were sampled at 10 kHz. Passive properties were obtained from the current evoked by a 200-ms hyperpolarising step from −60 to −80 mV, sampled at 250 kHz, with access resistance estimated from the peak of the capacitive current, using custom MATLAB functions. Spontaneous excitatory and inhibitory postsynaptic currents were then recorded for 5 min each at −70 mV and +15 mV and detected with MiniAnalysis (Synaptosoft) with amplitude thresholds of 20–35 pA, set for each neuron; frequency was the number of events per 300 s and amplitude the mean amplitude of the events. Neurons were included if their spontaneous currents were recorded and analysed, and excluded if their access resistance was above 30 MΩ. In total, 14 control, 6 LPS-treated and 10 LPS + IFN-γ-treated neurons were analysed.

For cell-death staining, slices were incubated after 72 h with CellEvent Caspase-3/7 Green ReadyProbes Reagent (Thermo Fisher, R37111; 50 µl in 500 µl of culture medium) for 1 h and then with propidium iodide (5 µg/ml) for 30 min, both at 37 °C, fixed in 4% paraformaldehyde for 25–30 min, stained with Hoechst (1:1,000) for 15 min, mounted in Mowiol and imaged on an LSM 880 confocal microscope (Zeiss) with a 20× objective as tiled z-stacks of three planes. Cell death was measured in ZEN (Zeiss) as the background-subtracted fluorescence per area of each slice, in 15 control, 13 LPS, 12 LPS + IFN-γ and 12 NMDA + 4-AP slices, pooled from two experiments. IL-6, TNFα, IL-10 and IL-1β were measured by ELISA in the medium of the same wells after 24, 48 and 72 h (six wells per group and time point; 150 µl of medium was sampled from each well at each time point).

### Statistics

Tests were two-sided, and P < 0.05 was considered significant. The unit of replication is stated in each legend: libraries for snRNA-seq, culture-medium samples for the multiplex assay, regions (with a check on slice means) for immunohistochemistry, slices for HCR FISH, field potentials and cell death, wells for the cytokines of the add-back experiment, and neurons for patch clamp. Cell-type proportions were compared with Welch’s t tests on per-library percentages, with Bonferroni correction across the 11 cell types; multiplex analytes with two-sided Wilcoxon rank-sum tests, with Holm correction across the 12 analytes with at least one reading at or above the LLOQ; and the ELISAs of Additional file 1 with Kruskal–Wallis tests followed by Dunn’s tests (Bonferroni adjustment). Immunohistochemical counts were compared with exact Mann–Whitney tests on regions, and HCR FISH measures with Welch’s t test on slice means. Patch-clamp properties and the time to the first SLE were compared with Student’s unpaired t test where both groups were consistent with normality (Shapiro–Wilk test) and otherwise with the Mann–Whitney test, with Holm-adjusted P values across the seven patch-clamp properties; power ratios were compared with the Mann–Whitney test and the proportion of slices with SLEs at baseline with Fisher’s exact test. To show how large an effect each electrophysiological comparison could exclude, we report the 95% confidence interval of the difference in means (Student’s t test), of the Hodges–Lehmann shift (Mann–Whitney test; on log-transformed ratios for power) or of the conditional maximum-likelihood odds ratio (Fisher’s exact test). In the add-back experiment, each measure was compared with Mann–Whitney tests (LPS vs control, LPS + IFN-γ vs control and LPS + IFN-γ vs LPS), with Holm correction across these three comparisons, and is shown as median (IQR) with Hodges–Lehmann effect sizes computed on log-transformed values. Cytokines were compared at each time point (Holm correction across the nine tests of each cytokine), and each cell-death stain between each treatment and control and between the two LPS groups (Holm correction across four tests). Data are shown as mean ± SEM unless stated otherwise. All statistics were computed in R with the scripts in the paper’s repository (Availability of data and materials).

### Use of large language models

Large language models assisted with code and text under the authors’ direction. The R scripts for the snRNA-seq processing pipeline and the main snRNA-seq analyses were written by the authors without AI assistance; language models were later used to check this code and, in places, to extend the analyses. Claude (Anthropic) helped to write the Fiji macros used to analyse the HCR FISH images. Gemini (Google) drafted plotting scripts for some snRNA-seq panels, and an OpenAI model wrote the scripts that prepared the multiplex-assay data and plotted Fig. 1b. During the preparation of this manuscript, Claude (Anthropic, used through Claude Code) helped to audit data provenance, port and check the analysis code in the paper’s repository, re-run analyses, assemble figure panels, check candidate references and draft text. The authors reviewed the code and checked its output against the data, verified every reference against its source, and take full responsibility for the content of this article.

## Results

### LPS evokes an innate inflammatory response in hippocampal organotypic slices without altering their cellular composition

To isolate the brain’s intrinsic innate response, we exposed mouse hippocampal organotypic slices to 10 ng/ml LPS, the lowest concentration in a dose–response series to raise IL-6 and TNFα release significantly, for 24 hours, starting once the cytokine release provoked by slicing had subsided (Fig. 1a and Additional file 1). This evoked a robust innate inflammatory response. IL-6 and TNFα, below the limit of quantification in every control sample, rose to medians of 1,865 and 96 pg/ml, the chemokines CCL2, CCL7, CXCL1, CXCL2, CCL5 and CXCL10 rose at least 16-fold, and TIMP-1 (tissue inhibitor of metalloproteinases 1) rose more than 6-fold (n = 17 samples per condition; all P < 0.0001; Fig. 1b). The response did not, however, extend to IL-1α, IL-1β or IFN-γ, which remained below the limit of quantification in every sample (Additional file 1c).

To resolve the response by cell type, we performed single-nucleus RNA sequencing (snRNA-seq) on four control and four LPS-treated samples, each a pool of 36 slices (Fig. 1c). The 53,978 nuclei retained (Methods) resolved into 11 major cell types: astrocytes, microglia, oligodendrocyte precursor cells (OPCs), oligodendrocytes, ependymal cells, endothelial cells, pericytes, excitatory neurons, dentate granule cells, Cajal–Retzius cells and inhibitory interneurons (Fig. 1d,f). Nuclei from control and LPS-treated slices were intermingled within every cluster (Fig. 1e), consistent with LPS acting on the resident cell types rather than giving rise to transcriptionally distinct cell states. Importantly, LPS did not alter the proportion of any cell type (n = 4 libraries per condition; P = 1 after Bonferroni correction; Fig. 1g,h), although microglia tended to increase, from 4.2 ± 0.9% to 7.6 ± 1.4% of nuclei (uncorrected P = 0.10). Immunostaining confirmed this in intact tissue: the proportions of cells that were S100β⁺ astrocytes, IBA1⁺ microglia or NeuN⁺ neurons did not differ between conditions (n = 6 CA3 regions from 3 slices per condition; P ≥ 0.48; Fig. 1i–k). Innate inflammation therefore left the cellular composition of the slices intact.

### LPS evokes a transcriptional response concentrated in astrocytes and microglia

To determine how each cell type responds, we compared gene expression between control and LPS-treated slices within each of the 11 cell types by pseudobulk analysis (Methods). This identified 900 differentially expressed genes (DEGs; adjusted P < 0.05) in at least one cell type (Fig. 2a and Additional file 2). The response was strikingly cell-type-specific. Astrocytes and microglia accounted for 94% of DEGs, with 535 and 397, respectively, whereas no other non-neuronal cell type had more than 31, and the four neuronal types together had only 22, 19 of them up-regulated (Fig. 2a, inset). This paucity of neuronal changes is unlikely to reflect a lack of statistical power, as neurons made up almost half of all nuclei (Fig. 1g,h).

Most DEGs changed in a single cell type, 465 only in astrocytes and 329 only in microglia (Fig. 2a). Of the eight genes that changed in three or four cell types, seven were up-regulated: the interferon-stimulated genes *Ddx60*, *Rnf213*, *Stat1*, *Eif2ak2* and *Oasl2*, and the MHC class I genes *H2-K1* and *H2-D1*. The same programme dominated the 30 most significant up-regulated DEGs, which included interferon-response genes such as *Stat1*, *Stat2*, *Irf7* and *Cxcl10* and three MHC class I genes, alongside microglial genes such as *Aoah*, whose product deacylates and hence inactivates LPS [56, 57], and *Pid1*, which we examine below (Figs. 2b and 6). DEG induction was most pronounced in astrocytes and microglia, also evident in the less numerous vascular and ependymal cells, and limited in neurons (Fig. 2b), although the most significant DEGs of excitatory neurons were themselves interferon-stimulated genes, led by *Stat1*, *Rnf213* and *Stat2*. Neurons may therefore sense the inflammatory milieu, yet mount only a restricted response (Fig. 7). LPS thus evokes a transcriptional response concentrated in astrocytes and microglia and carrying a prominent interferon signature, whilst largely sparing neurons.

### LPS induces interferon and NF-κB programmes in astrocytes

Given that astrocytes mounted the largest response, we examined it in more detail. The most significant changes were the induction of the MHC class I genes *H2-K1*, *H2-D1* and *H2-Q4* and of interferon-stimulated genes such as *Ddx60*, *Stat2*, *Irf7* and *Cxcl10*, together with *Lcn2* and *Timp1*, established markers of reactive astrocytes [35, 58], whereas down-regulated genes changed more modestly (Fig. 3a).

To determine which arms of the innate immune response LPS engaged, we tested functional modules and published astrocyte signatures for enrichment among genes ranked by their change (Fig. 3b; Methods). All six modules were enriched among up-regulated genes, most strongly the interferon-α and interferon-γ responses (normalised enrichment scores, NES, of 3.11 and 3.14; adjusted P < 10⁻²⁶), followed by IL-6/JAK/STAT3 signalling, MHC class I antigen presentation and TNFα signalling via NF-κB (NES 2.49–2.66; adjusted P < 10⁻⁹) and, more weakly, complement (NES 1.60; adjusted P = 0.002). LPS thus engaged both the interferon and the NF-κB arms. As IFN-γ itself remained below quantification in the medium (Additional file 1c), and over half of the interferon-γ leading-edge genes (51 of 93) also belong to the interferon-α set, this signature most likely reflects type I interferon rather than IFN-γ. The response also resembled reactive states described in vivo, with enrichment for the pan-reactive astrocyte genes induced by LPS and ischaemia (NES 2.33; adjusted P = 7.8 × 10⁻⁹) and for the interferon-responsive astrocytes identified after systemic LPS (NES 2.31; adjusted P = 1.3 × 10⁻¹¹) [35, 36]. The LPS-induced (“A1”) and ischaemia-induced (“A2”) signatures (Methods) were both enriched too, but through different arms: six of the seven A1 genes driving the enrichment belonged to the interferon, MHC class I or interferon-responsive sets, and five of the eight A2 genes to the TNFα/NF-κB or IL-6/JAK/STAT3 modules.

Strikingly, the two arms differed in their cellular distribution (Fig. 3c). While several interferon-related genes were up-regulated in astrocytes in response to LPS, none of the nine interferon-related genes shown (the interferon, MHC class I and interferon-responsive rows of Fig. 3c) were expressed most highly in astrocytes. Instead, each of these genes peaked in LPS-treated microglia, endothelial cells, ependymal cells or pericytes. By contrast, nine of the 12 NF-κB, IL-6/JAK/STAT3, complement and pan-reactive genes shown, including *Cebpd*, *Bcl3*, *Il1r1*, *Timp1* and *Lcn2*, were expressed most highly in LPS-treated astrocytes. An unbiased analysis of Gene Ontology terms agreed, highlighting innate immunity, host defence and type II interferon among genes up-regulated in astrocytes (NES 1.92–2.02; adjusted P < 10⁻⁶; Fig. 3d), whereas down-regulated genes showed no comparably coherent enrichment (Additional file 3). LPS therefore drives astrocytes into a reactive state that combines an interferon response shared with microglia and vascular cells, with an NF-κB and IL-6/JAK/STAT3 programme most pronounced in astrocytes themselves.

### LPS induces *Timp1* selectively in astrocytes, a change detected even when nuclei are pooled

To validate these responses in tissue, and to ask how a change confined to one cell type appears in a bulk measurement, we examined one gene that LPS induced selectively in each of the two responding glial types: *Timp1* in astrocytes, whose protein also rose more than 6-fold in the medium (Fig. 1b), and *Pid1* in microglia (Fig. 6). *Timp1* was expressed mainly by astrocytes, which made up almost 90% of the nuclei in which it was detected and were the only cell type with enough *Timp1* transcripts to be tested (Methods). In astrocytes, LPS raised its detection from 3.5% to 30% of nuclei (log2FC 4.63, adjusted P = 4.7 × 10⁻⁷; Fig. 4a–c,e; here and below, the percentages of nuclei in which a gene is detected are compared after matching sequencing depth; Methods). Because astrocytes are abundant, about 30% of all nuclei, and few other nuclei expressed *Timp1*, its increase was also evident when the nuclei of all cell types were pooled in each library, as in a bulk measurement (adjusted P = 4.6 × 10⁻⁷; Fig. 4d).

**Fig. 4.**
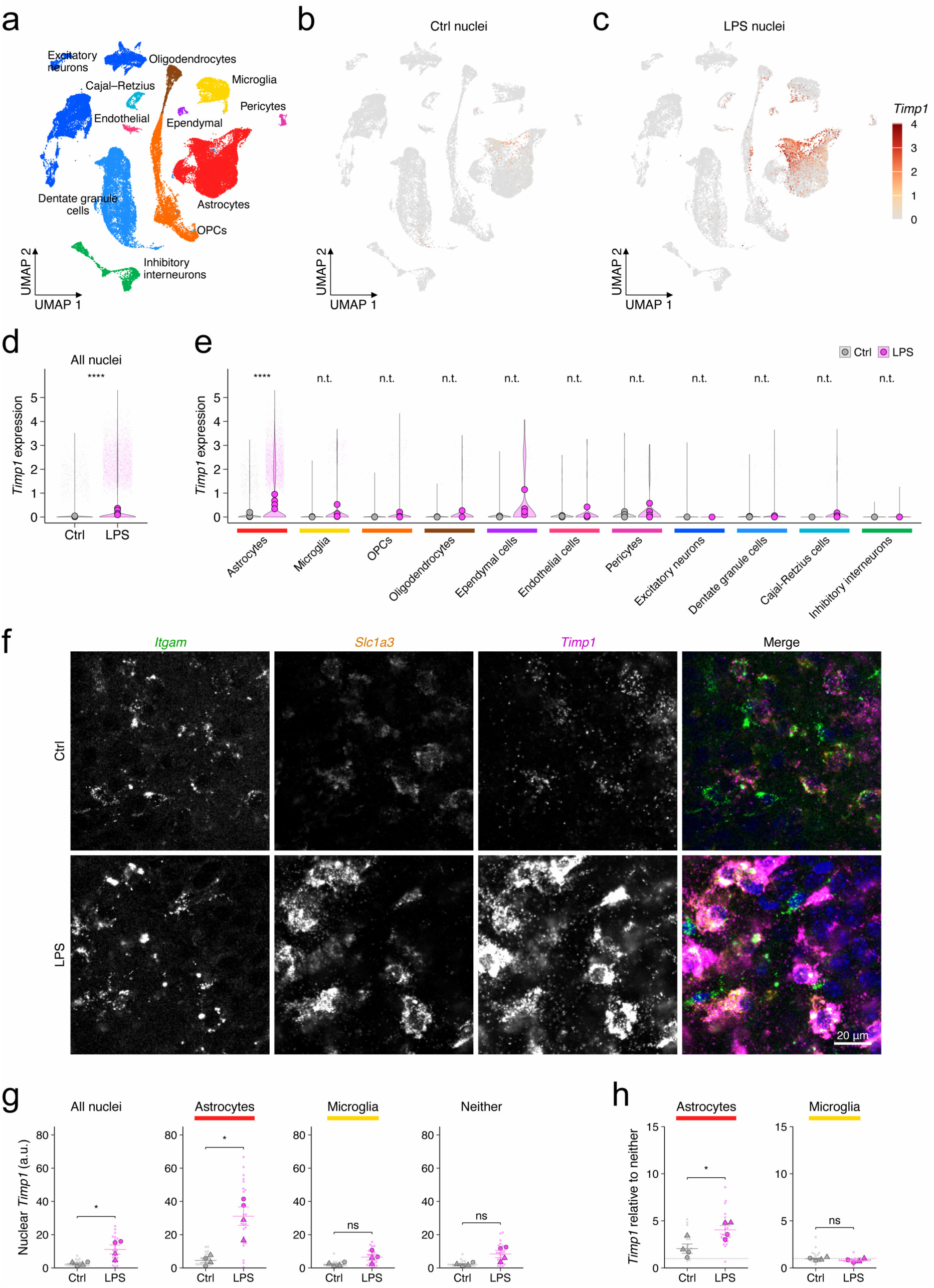
LPS induces *Timp1* selectively in astrocytes, a change detected even when nuclei are pooled. **a** UMAP of control and LPS-treated nuclei (27,488 and 26,490 nuclei; 4 libraries per condition), coloured by cell type. **b, c** *Timp1* expression (log-normalised, depth-matched) in control (b) and LPS-treated (c) nuclei, on one colour scale capped at the 99th percentile of expressing nuclei. Higher-expressing nuclei are drawn on top. **d, e** *Timp1* expression (as in b and c) in all nuclei (d) and in each cell type (e), in control (grey) and LPS-treated (magenta) nuclei. Violins show the distribution across nuclei, scaled to the same width; dots, individual nuclei; large points, library means. Labels give the adjusted P of the pseudobulk DESeq2 comparison of LPS-treated and control libraries (n = 4 per condition); for d, the counts of all nuclei in each library were summed before testing. n.t., not tested (too few *Timp1* transcripts in that cell type to pass the expression filters; Methods). **f** Hybridisation chain reaction fluorescence in situ hybridisation (HCR FISH) for *Itgam* (microglia), *Slc1a3* (astrocytes) and *Timp1* in a control and an LPS-treated slice. Images show the middle of three optical sections, and the central 106 × 106 µm of the imaged field. Merge: *Timp1* magenta, *Itgam* green, *Slc1a3* orange, Hoechst blue. Each channel has the same display range in both slices. Scale bar, 20 µm. **g** Mean nuclear *Timp1* fluorescence in all nuclei, and in nuclei classified as astrocytes (*Slc1a3*⁺*Itgam*⁻), microglia (*Itgam*⁺*Slc1a3*⁻) or neither. **h** Nuclear *Timp1* in astrocytes and in microglia, relative to that in nuclei of neither type in the same slice. In g and h, large symbols are slices (n = 4 control and 4 LPS-treated), shaped by well (two slices per well); small points, imaging positions (up to six per slice); lines, mean ± SEM of the slices. Welch’s t test on slice means: ns, P ≥ 0.05; *P < 0.05; ****P < 0.0001.

We then examined *Timp1* in tissue by hybridisation chain reaction fluorescence in situ hybridisation (HCR FISH) [54], together with the astrocyte and microglia markers *Slc1a3* and *Itgam*, in 4 control and 4 LPS-treated slices (Fig. 4f). As in the snRNA-seq data, *Timp1* was enriched in astrocytes: in both conditions, astrocyte nuclei contained more *Timp1* than nuclei classified as neither astrocyte nor microglia, whereas microglial nuclei contained about the same (Fig. 4h). LPS raised nuclear *Timp1* 6.9-fold in astrocytes (P = 0.014; Fig. 4g) and doubled its enrichment in astrocytes relative to other nuclei (P = 0.024; Fig. 4h), whereas smaller increases in microglia and other nuclei were not significant. Because few other nuclei contained *Timp1*, pooling them with astrocytes diluted its induction little: the increase remained evident across all nuclei (4.5-fold; P = 0.048) and across whole images (8.1-fold; P = 0.021), the closest analogue of a bulk measurement.

### LPS induces an innate immune programme and down-regulates homeostatic genes in microglia

Microglia mounted the second-largest response, with 397 DEGs, more than half of them down-regulated (Fig. 5a). The most significant up-regulated gene was *Pid1*, which we validate below (Fig. 6). LPS also induced *Aoah*, *Msr1* and *Adgre1*, from 10–18% to 52–59% of microglial nuclei, MHC class I genes and inflammatory mediators such as *Ccl5*, *Ccl2*, *Il1b* and *Cd274*, with *Ccl5* rising from 0.2% to 41% of nuclei (Fig. 5a and Additional file 2). Many of the most significant changes, however, were decreases. *Siglech*, a microglia-specific marker [59], fell from 23% to fewer than 1% of microglial nuclei, and LPS reduced genes of the homeostatic microglial signature, including *P2ry12*, *Gpr34* and *Sall1* [37, 60], so that these markers may fail to identify microglia in inflamed tissue.

**Fig. 5.**
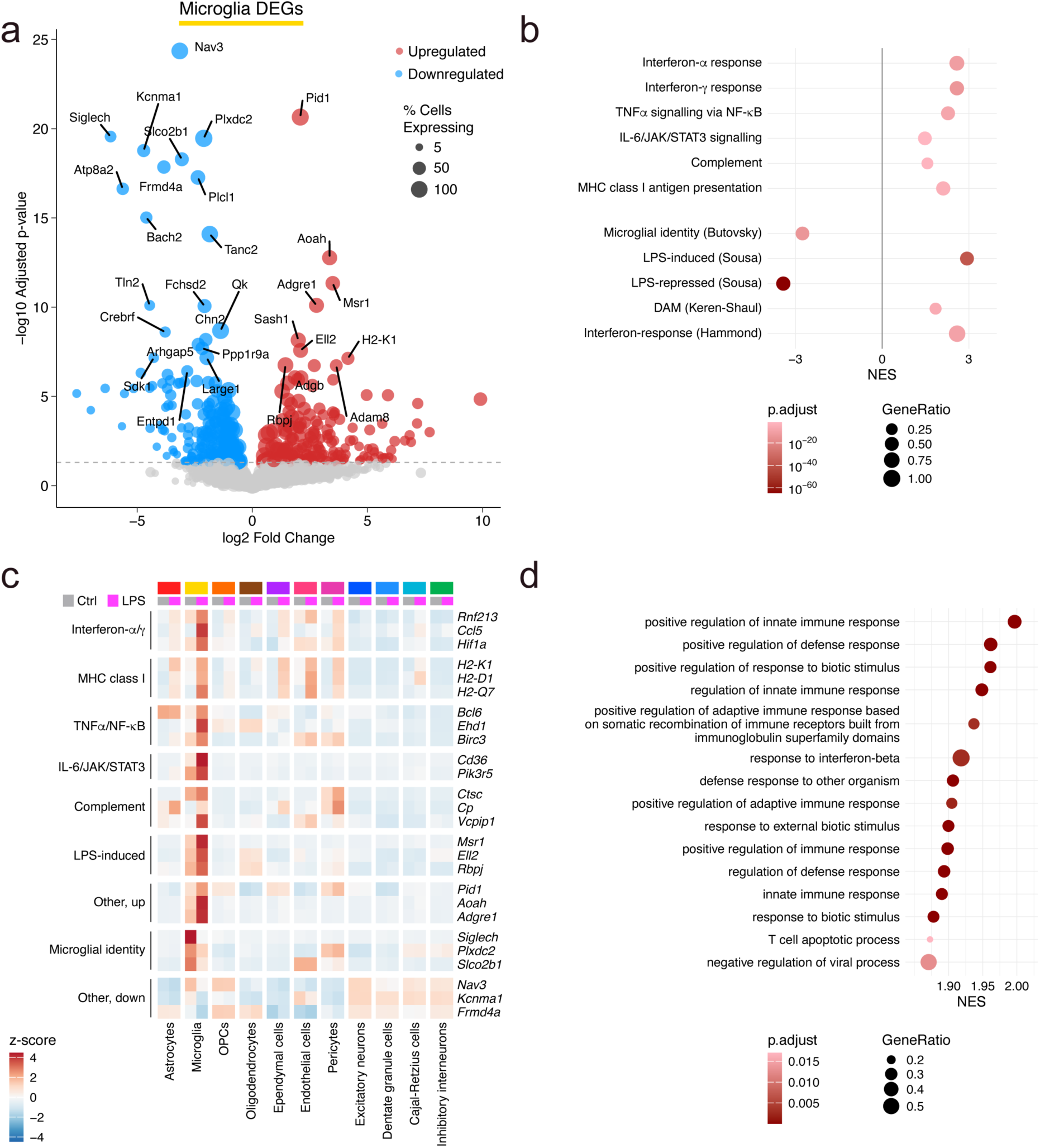
LPS induces an innate immune programme and down-regulates homeostatic genes in microglia. **a** Volcano plot of the pseudobulk DESeq2 comparison of LPS-treated and control microglia (n = 4 libraries per condition). Each point is a gene with an adjusted P; up-regulated (red) and down-regulated (blue) DEGs have Benjamini–Hochberg adjusted P < 0.05 (dashed line), and other genes are grey. Point size shows the percentage of microglial nuclei in which the gene was detected, in the condition in which it is higher, after matching sequencing depth between conditions. The 30 most significant DEGs are labelled. **b** Enrichment of the functional modules of Fig. 3b (top) and of published microglial signatures (bottom: microglial identity genes [37]; genes induced and repressed by systemic LPS [38]; disease-associated microglia, DAM [39]; interferon-response microglia [40]) among all tested genes, ranked by the DESeq2 Wald statistic. NES, normalised enrichment score. Point size: fraction of the set’s genes in the leading edge (GeneRatio). Colour: adjusted P. **c** Expression of the microglial DEGs behind b in control (grey) and LPS-treated (magenta) nuclei of each cell type: the three most significant up-regulated DEGs of each module (the two interferon Hallmarks combined), of the LPS-induced genes and of genes in none of these sets (“Other, up”), and the three most significant down-regulated DEGs among the microglial identity genes and among the rest (“Other, down”). Each gene appears once, under the first group containing it. Values are average expression, scaled across columns (z-score). **d** Gene Ontology Biological Process terms enriched among genes up-regulated in microglia, ranked and shown as in Fig. 3d. Point size and colour as in b.

**Fig. 6.**
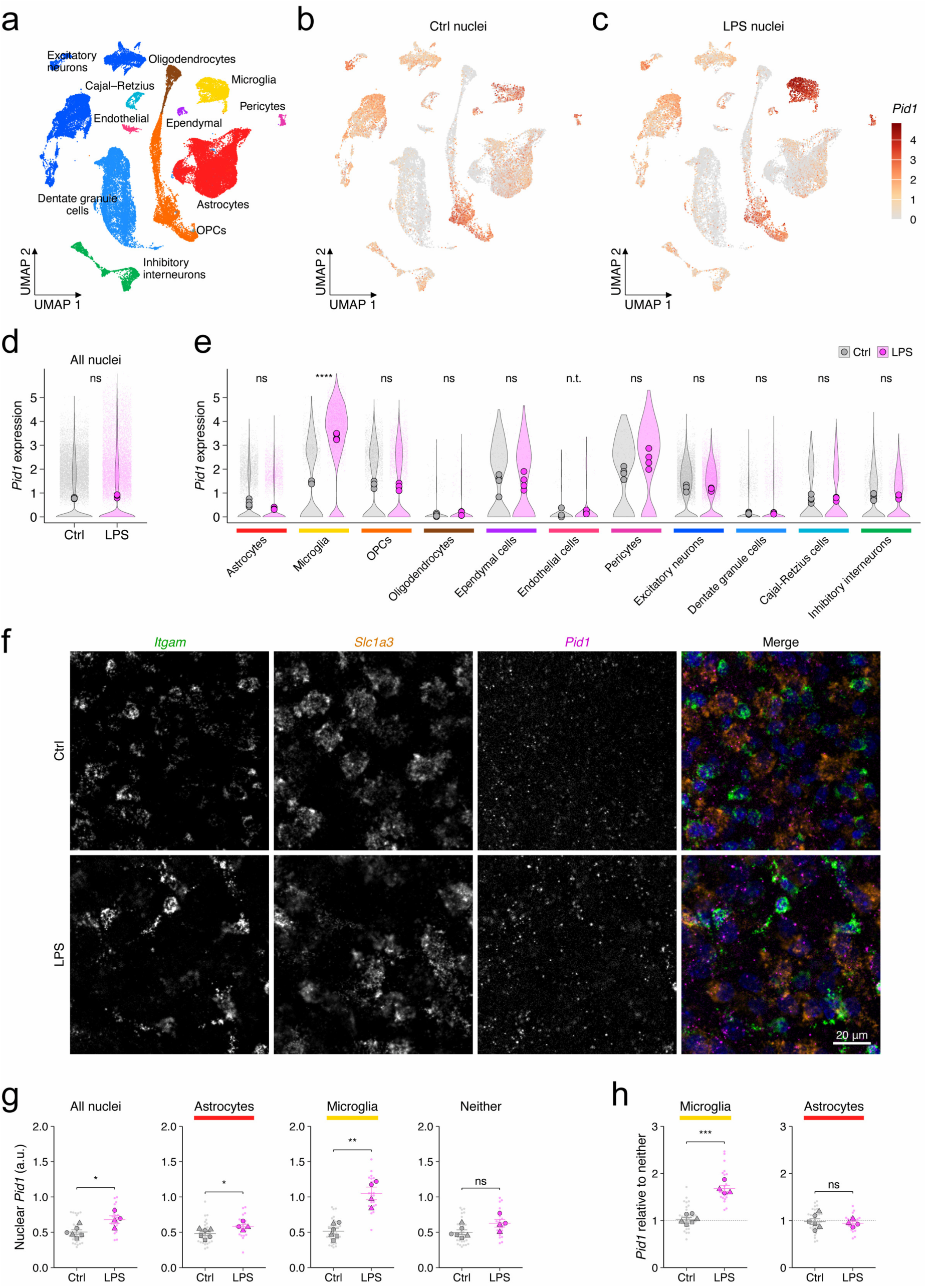
LPS induces *Pid1* selectively in microglia, a change diluted when nuclei are pooled. **a** UMAP of control and LPS-treated nuclei (27,488 and 26,490 nuclei; 4 libraries per condition), coloured by cell type. **b, c** *Pid1* expression (log-normalised, depth-matched) in control (b) and LPS-treated (c) nuclei, on one colour scale capped at the 99th percentile of expressing nuclei. Higher-expressing nuclei are drawn on top. **d, e** *Pid1* expression (as in b and c) in all nuclei (d) and in each cell type (e), in control (grey) and LPS-treated (magenta) nuclei. Violins show the distribution across nuclei, scaled to the same width; dots, individual nuclei; large points, library means. Labels give the adjusted P of the pseudobulk DESeq2 comparison of LPS-treated and control libraries (n = 4 per condition); for d, the counts of all nuclei in each library were summed before testing. n.t., not tested (too few *Pid1* transcripts in that cell type to pass the expression filters; Methods). **f** HCR FISH for *Itgam* (microglia), *Slc1a3* (astrocytes) and *Pid1* in a control and an LPS-treated slice. Images show one optical section, and the central 106 × 106 µm of the imaged field. Merge: *Pid1* magenta, *Itgam* green, *Slc1a3* orange, Hoechst blue. Each channel has the same display range in both slices. Scale bar, 20 µm. **g** Mean nuclear *Pid1* fluorescence in all nuclei, and in nuclei classified as astrocytes (*Slc1a3*⁺*Itgam*⁻), microglia (*Itgam*⁺*Slc1a3*⁻) or neither. **h** Nuclear *Pid1* in microglia and in astrocytes, relative to that in nuclei of neither type in the same slice. In g and h, large symbols are slices (n = 6 control and 4 LPS-treated), shaped by well (two slices per well); small points, imaging positions (six per slice); lines, mean ± SEM of the slices. Welch’s t test on slice means: ns, P ≥ 0.05; *P < 0.05; **P < 0.01; ***P < 0.001; ****P < 0.0001.

Like astrocytes, microglia engaged the interferon-α and interferon-γ responses, TNFα signalling via NF-κB and MHC class I antigen presentation (NES 2.11–2.58; adjusted P ≤ 7.5 × 10⁻⁵), but IL-6/JAK/STAT3 signalling and complement only weakly (Fig. 5b). Their response closely resembled that of microglia to systemic LPS in vivo: the genes that systemic LPS induces and represses [38] were enriched among up- and down-regulated genes, respectively (NES 2.93 and −3.42; adjusted P < 10⁻³⁸). Up-regulated genes were also enriched for the signatures of interferon-response [40] and, more weakly, disease-associated microglia [39] (Fig. 5b).

In contrast to astrocytes, whose interferon-related genes were shared with other cell types (Fig. 3c), the microglial response was largely specific to microglia: 18 of the 20 up-regulated genes shown were expressed most highly in LPS-treated microglia, and the down-regulated homeostatic genes most highly in control microglia (Fig. 5c). Some down-regulated genes, such as *Kcnma1* and *Frmd4a*, were nonetheless expressed more highly in endothelial cells and OPCs than in microglia, so their decrease in microglial nuclei may partly reflect ambient RNA [61]. Gene Ontology analysis confirmed the enrichment of innate immune, defence and interferon responses among up-regulated genes (NES 1.87–2.00; adjusted P ≤ 0.017; Fig. 5d). LPS thus drives microglia away from their homeostatic state and towards an activated state resembling their response to systemic LPS in vivo.

### LPS induces *Pid1* selectively in microglia, a change diluted when nuclei are pooled

Single-nucleus resolution can also reveal changes that bulk measurements would dilute. *Pid1*, which encodes phosphotyrosine interaction domain-containing protein 1, illustrates this: although it was the most significant up-regulated gene in microglia (Fig. 5a), in control slices it was detected in 52–71% of excitatory neuron, pericyte, ependymal, inhibitory interneuron and OPC nuclei, more than in microglial nuclei (48%; Fig. 6a–c,e), and microglia contributed only 4% of its counts. LPS raised *Pid1* in microglia, to 87% of nuclei (log2FC 2.08, adjusted P = 2.2 × 10⁻²¹), but in none of the other cell types tested (adjusted P ≥ 0.16), so that when the nuclei of all cell types were pooled in each library, as in a bulk measurement, *Pid1* expression was unchanged (adjusted P = 0.96; Fig. 6d).

HCR FISH in 6 control and 4 LPS-treated slices confirmed this in tissue (Fig. 6f). *Pid1* was present in nuclei of every class, and LPS raised it most in microglia, in which it doubled (P = 0.0045), against smaller increases in astrocytes (1.21-fold, P = 0.032) and other nuclei (1.25-fold, P = 0.10; Fig. 6g). Relative to other nuclei in the same slice, which controls for differences in labelling between slices, *Pid1* increased in microglia (P = 0.00033) but not in astrocytes (P = 0.65; Fig. 6h). The increase was attenuated across all nuclei (1.35-fold, P = 0.034) and absent across whole images, the closest analogue of a bulk measurement (1.06-fold, P = 0.64), in contrast to the 8.1-fold increase in *Timp1*. Changes confined to one of the many cell types that express a gene are therefore likely to be missed by bulk measurements.

### Neurons mount only a restricted transcriptional response to LPS

Neurons, by contrast, showed remarkably few transcriptional changes: 14 DEGs in excitatory neurons, 7 in dentate granule cells, 1 in inhibitory interneurons and 0 in Cajal–Retzius cells (Fig. 7a–d), although excitatory neurons were almost as numerous as astrocytes, and inhibitory interneurons as microglia. The response of excitatory neurons was dominated by interferon-stimulated genes, which made up 9 of their 13 up-regulated genes, including *Stat1*, *Stat2*, *Rnf213* and *Ifit1* (Fig. 7a), yet even *Stat1*, the most significant, was detected in fewer than 30% of their nuclei after LPS (from 4.7%).

**Fig. 7.**
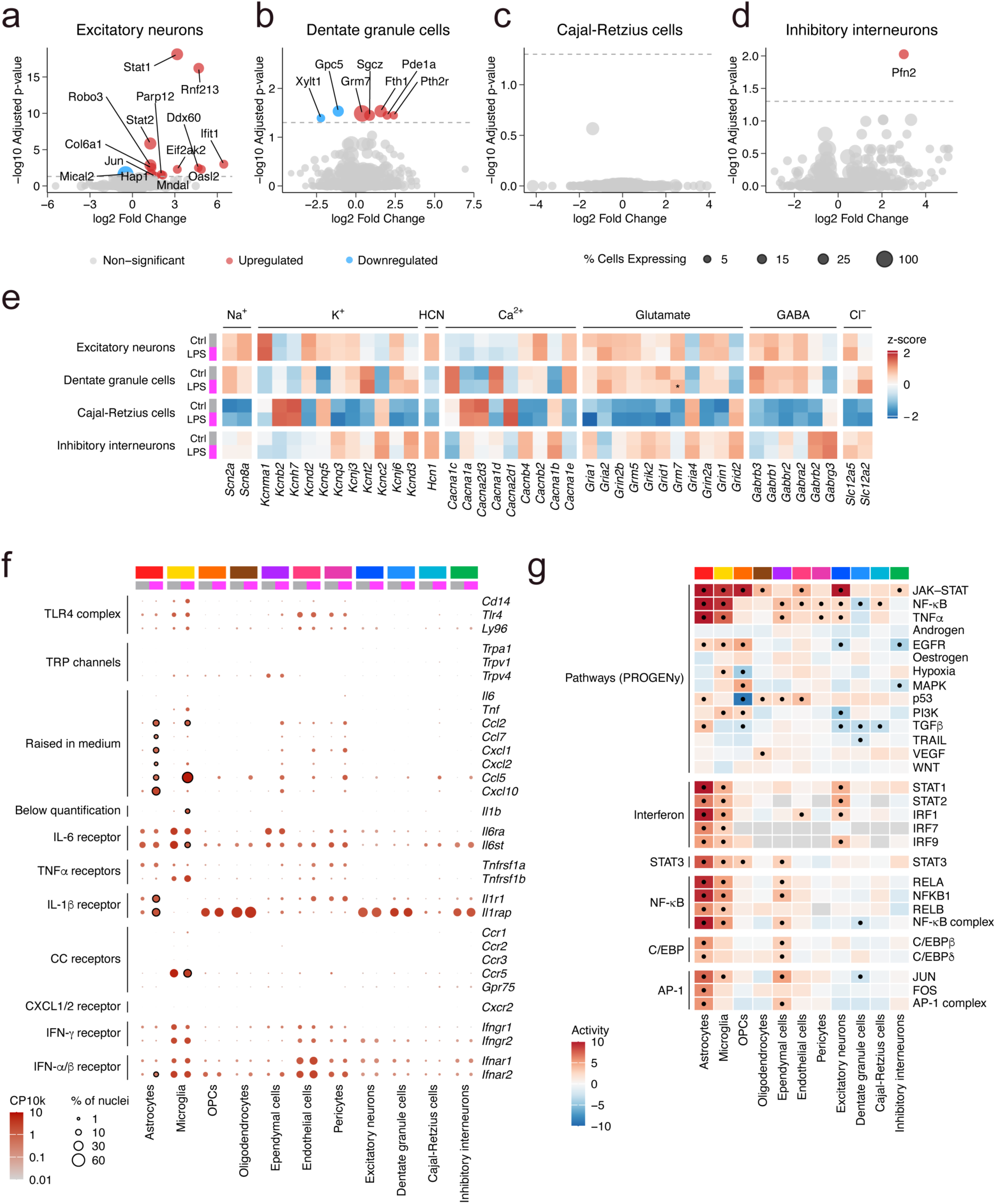
Neurons mount a restricted, interferon-led response to LPS, with few receptors for inflammatory mediators. a–d. Volcano plots of the pseudobulk DESeq2 comparison of LPS-treated and control slices (n = 4 libraries per condition) for excitatory neurons (a), dentate granule cells (b), Cajal–Retzius cells (c) and inhibitory interneurons (d). Each point is a tested gene; up-regulated (red) and down-regulated (blue) DEGs have Benjamini–Hochberg adjusted P < 0.05 (dashed line), and other genes are grey. Point size, the percentage of that cell type’s nuclei in which the gene was detected (depth-matched), in the condition in which it is higher. All DEGs are labelled. Fold changes are unshrunk; x-axis scales differ between panels. **e** Expression of excitability genes in control (grey) and LPS-treated (magenta) nuclei of each neuronal type. The genes shown are the 40 genes from Additional file 4 detected in the highest proportion of neuronal nuclei, from the main families of excitability genes (voltage-gated Na⁺, K⁺ and Ca²⁺ channels, hyperpolarisation-activated cyclic nucleotide-gated (HCN) channels, and glutamate and GABA receptors), together with the Cl⁻ cotransporters KCC2 (*Slc12a5*) and NKCC1 (*Slc12a2*). Values are average expression, scaled across the eight rows (z-score). Asterisk, the only DEG among these genes, *Grm7* in dentate granule cells (adjusted P = 0.033). **f** Detection of transcripts of the LPS receptor complex, of transient receptor potential (TRP) channels that sense LPS in peripheral sensory neurons, and of the mediators raised in the medium (Fig. 1b), IL-1β (below quantification) and their receptors (IUPHAR/BPS Guide to PHARMACOLOGY), in control (grey) and LPS-treated (magenta) nuclei of each cell type. Size, percentage of nuclei (depth-matched); colour, counts per 10,000 (mean of 4 libraries); outline, a DEG. **g** Activity of signalling pathways (PROGENy) and transcription factors (CollecTRI), inferred with decoupleR from each cell type’s DESeq2 statistics (LPS relative to control). Colour, activity score (capped at ±10); dot, adjusted P < 0.05 across the grid; grey, fewer than 5 targets tested.

Because neuronal excitability is set by the ion channels, transporters and receptors that a neuron expresses, we next asked whether LPS altered the expression of these genes. Of 407 such genes (Additional file 4; Methods), 266 passed the expression filters in at least one neuronal type, and only one changed: *Grm7*, which encodes the metabotropic glutamate receptor mGluR7, rose slightly in dentate granule cells (log2FC 0.40). The 40 most widely expressed channel and receptor genes, together with the Cl⁻ cotransporters KCC2 and NKCC1, were expressed almost identically in control and LPS-treated nuclei, cell type accounting for a median of 99% of the variation in each gene’s expression (Fig. 7e). This did not simply reflect a lack of statistical power: in excitatory neurons and dentate granule cells, the 95% confidence interval of the fold change excluded a change larger than 1.5-fold in either direction for 41 and 37 of these 42 genes, respectively, although estimates were less precise in the smaller neuronal populations (Additional file 4). Neurons thus mounted only a restricted, largely interferon-driven response, with almost no detectable change in the genes that govern their excitability.

### Neurons register the interferon arm of the response but not its NF-κB arm

We next asked whether neurons are equipped to sense LPS, or the mediators it induced, at all (Fig. 7f). *Tlr4*, which encodes the LPS receptor [62], was detected in 6–14% of microglial, endothelial and pericyte nuclei in either condition but in at most 0.9% of neuronal nuclei, and its co-receptor *Cd14* was largely confined to microglia, as in culture [63], whereas the TRP channels through which LPS excites peripheral sensory neurons [64, 65] were essentially absent from hippocampal neurons. Transcripts of the released mediators were likewise found in glia and vascular cells but in at most 1.2% of neuronal nuclei, apart from *Ccl5*, whose low-frequency detection in every cell type after LPS suggests ambient RNA [61]. Nor were neurons equipped to receive these signals: transcripts of the TNFα receptors, of the chemokine receptors for these mediators and of the IFN-γ receptor chain *Ifngr1* were each detected in at most 2% of neuronal nuclei, against up to 32% of microglial nuclei, and *Il1r1* and *Il6ra* in at most 5% of neuronal nuclei. By contrast, the type I interferon receptor chains *Ifnar1* and *Ifnar2* were detected in up to 10% of neuronal nuclei, at levels comparable to those in astrocytes. The scarcity of the other receptors in neuronal nuclei is therefore unlikely to reflect limited sequencing depth.

Consistent with this, inferred pathway and transcription-factor activities separated glia from neurons (Fig. 7g; Methods). In astrocytes and microglia, LPS engaged both the interferon arm (JAK–STAT signalling; STAT1, STAT2, IRF1 and IRF9) and the NF-κB arm (NF-κB and TNFα signalling; RELA, NFKB1 and RELB; adjusted P < 0.005 for each). In excitatory neurons, the interferon arm was active (adjusted P ≤ 0.014) but no NF-κB subunit, C/EBP or AP-1 factor was (adjusted P ≥ 0.10), and the NF-κB and TNFα pathways only weakly so (adjusted P = 0.049 and 0.040); nor was any NF-κB subunit activated in other neuronal populations. Neurons therefore register the interferon arm of the brain’s intrinsic innate response, but not its NF-κB arm.

### LPS has no detectable effect on the intrinsic properties of pyramidal neurons or on hippocampal network excitability

The near absence of neuronal transcriptional changes predicts that the electrical behaviour of neurons, and of the networks they form, should be preserved after LPS. To test this prediction, we made whole-cell patch-clamp recordings from CA1 and CA3 pyramidal neurons in control and LPS-treated slices (n = 17 and 20 cells; Fig. 8a), whose access resistance was comparable (Additional file 5). Membrane capacitance (170.0 ± 11.6 and 170.6 ± 8.4 pF in control and LPS-treated neurons, respectively; P = 0.97) and resting membrane potential (−62.6 ± 1.5 and −59.9 ± 1.8 mV; P = 0.27) were unchanged (Fig. 8c,e). Membrane resistance was nominally lower after LPS (from 163.2 ± 12.1 to 129.2 ± 10.1 MΩ; P = 0.037), but not after correction for the seven properties we compared (P = 0.26; Fig. 8b). A lower membrane resistance would be expected to reduce excitability, as more current is then needed to bring a neuron to threshold, yet neither spike threshold (P = 0.30) nor rheobase (median 139 and 129 pA; P = 0.31) was altered (Fig. 8f,g). Neurons fired similarly in both conditions (maximum rate, median 10 and 13 Hz; P = 0.19; Fig. 8d,h), and their maximum voltage-gated Na⁺ and K⁺ currents were unaffected (P = 0.97 and 0.82; Fig. 8i,j and Additional file 5). The 95% confidence intervals of these differences excluded large changes in membrane capacitance (−16% to +17% of the control mean), the Na⁺ current (−19% to +18%), the resting potential (−2.2 to +7.4 mV) and spike threshold (−1.9 to +6.0 mV), but were wider for rheobase (−46% to +13% of the control median) and the maximum firing rate (−20% to +120%), and so cannot exclude larger changes (Additional file 5).

**Fig. 8.**
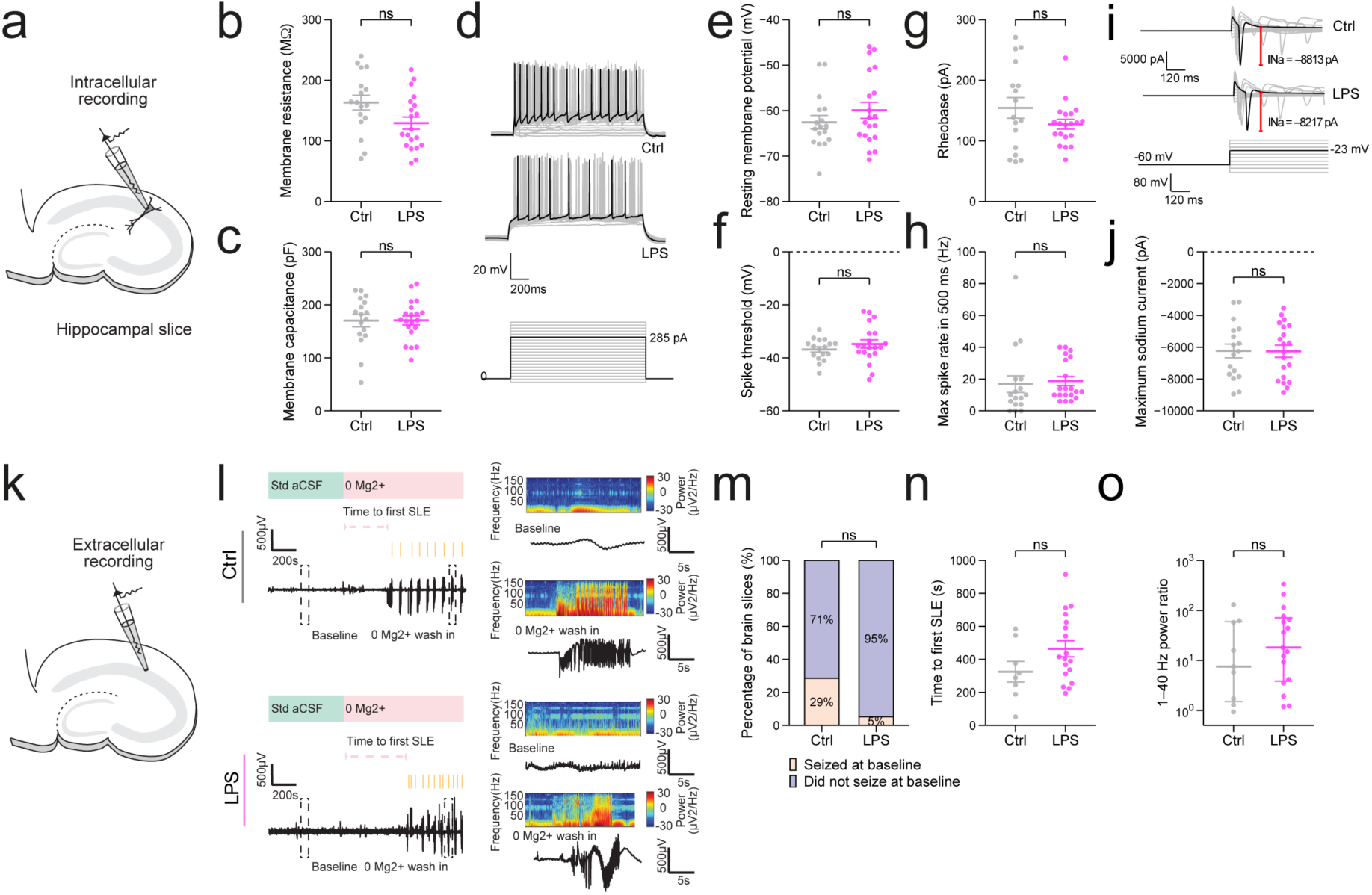
LPS has no detectable effect on neuronal intrinsic properties or network excitability. **A** Whole-cell recordings from CA1 and CA3 pyramidal neurons. The current (I) evoked by a voltage step (V) gives the passive properties. Slices were treated for 24 h from DIV 6 and recorded on DIV 7. **b, c** Membrane resistance (b) and capacitance (c). **d** Responses of a control (top) and an LPS-treated neuron (bottom) to current steps (20 pA increments); black, 285 pA. **e–h** Resting membrane potential (e), spike threshold (f), rheobase (g) and maximum firing rate in the first 500 ms of a step (h). **i** Currents evoked by voltage steps from −60 mV in a control (top) and an LPS-treated neuron (bottom); red arrows, peak sodium current. **j** Maximum sodium current. In b, c, e–h and j, points are neurons from control (grey; n = 17) and LPS-treated (magenta; n = 20) slices, recorded on two days, each with both conditions, and lines show mean ± SEM; ns, not significant (Holm-corrected across the seven properties): Student’s t test (b, c, e, f, j) or Mann–Whitney test (g, h). **k** Field-potential recordings from CA1. **l** Example recordings from a control (top) and an LPS-treated slice (bottom), in standard aCSF and after Mg²⁺ removal (0 Mg²⁺). Ticks, seizure-like events (SLEs); dashed lines, time to the first SLE. Right: spectrograms and expanded traces of the boxed baseline and 0 Mg²⁺ periods. **m** Percentage of slices with SLEs at baseline (n = 14 and 19 slices). ns, Fisher’s exact test. **n** Time to the first SLE after Mg²⁺ removal (n = 8 and 18). **o** Ratio of 1–40 Hz power after Mg²⁺ removal to baseline (n = 9 and 17); log scale. In n and o, points are slices without baseline SLEs, and lines show mean ± SEM (n) or median and IQR (o); ns, not significant: Student’s t test (n) and Mann–Whitney test (o).

Inflammation could also alter excitability at the level of the network, by modulating synaptic transmission or the glial regulation of extracellular glutamate and K⁺ [66, 67]. We therefore recorded local field potentials from CA1, first in standard artificial cerebrospinal fluid and then after removing extracellular Mg²⁺, which relieves the voltage-dependent block of NMDA receptors and reliably elicits seizure-like events (SLEs) in hippocampal slices [68, 69] (Fig. 8k,l). Spontaneous SLEs before Mg²⁺ removal were, if anything, rarer after LPS (4 of 14 control and 1 of 19 LPS-treated slices; P = 0.14; Fig. 8m). In the remaining slices, removing Mg²⁺ elicited SLEs after a similar latency (325 ± 63 and 464 ± 48 s in control and LPS-treated slices, respectively; n = 8 and 18; P = 0.11; Fig. 8n), and the 95% confidence interval of the difference in latency (−11% to +96% of the control mean) excludes any substantial acceleration of seizure onset by LPS. Removing Mg²⁺ also increased field-potential power to a similar extent in both conditions (median 7.5- and 18.1-fold; P = 0.40; Fig. 8o), although too variably between slices to constrain an effect. LPS, at a concentration and duration sufficient to evoke a robust innate inflammatory response (Fig. 1b), therefore had no detectable effect on the intrinsic properties of pyramidal neurons or on the propensity of the hippocampal network to generate seizure-like activity, and the non-significant differences pointed in no consistent direction.

### Supplying IFN-γ, which the intrinsic innate response lacks, depresses synaptic transmission onto pyramidal neurons

Neurons were thus spared by the brain’s intrinsic innate response, but this could reflect a resilience of neurons to inflammation as such, or the absence from this response of the signals needed to alter their function. One conspicuous absence was IFN-γ, which remained below the limit of quantification after LPS and which in vivo is supplied by peripheral immune cells. In hippocampal slice cultures, activating TLR4 or IFN-γ receptors alone only moderately alters neuronal function, whereas activating both causes severe dysfunction and death [20]. We therefore predicted that supplying IFN-γ would alter neuronal function where LPS alone did not. To test this, we exposed slices for 72 hours to LPS at 10 µg/ml, alone or with IFN-γ (100 ng/ml), and recorded spontaneous synaptic currents from CA1 and CA3 pyramidal neurons, with control and treated neurons recorded on the same days (Fig. 9a).

**Fig. 9.**
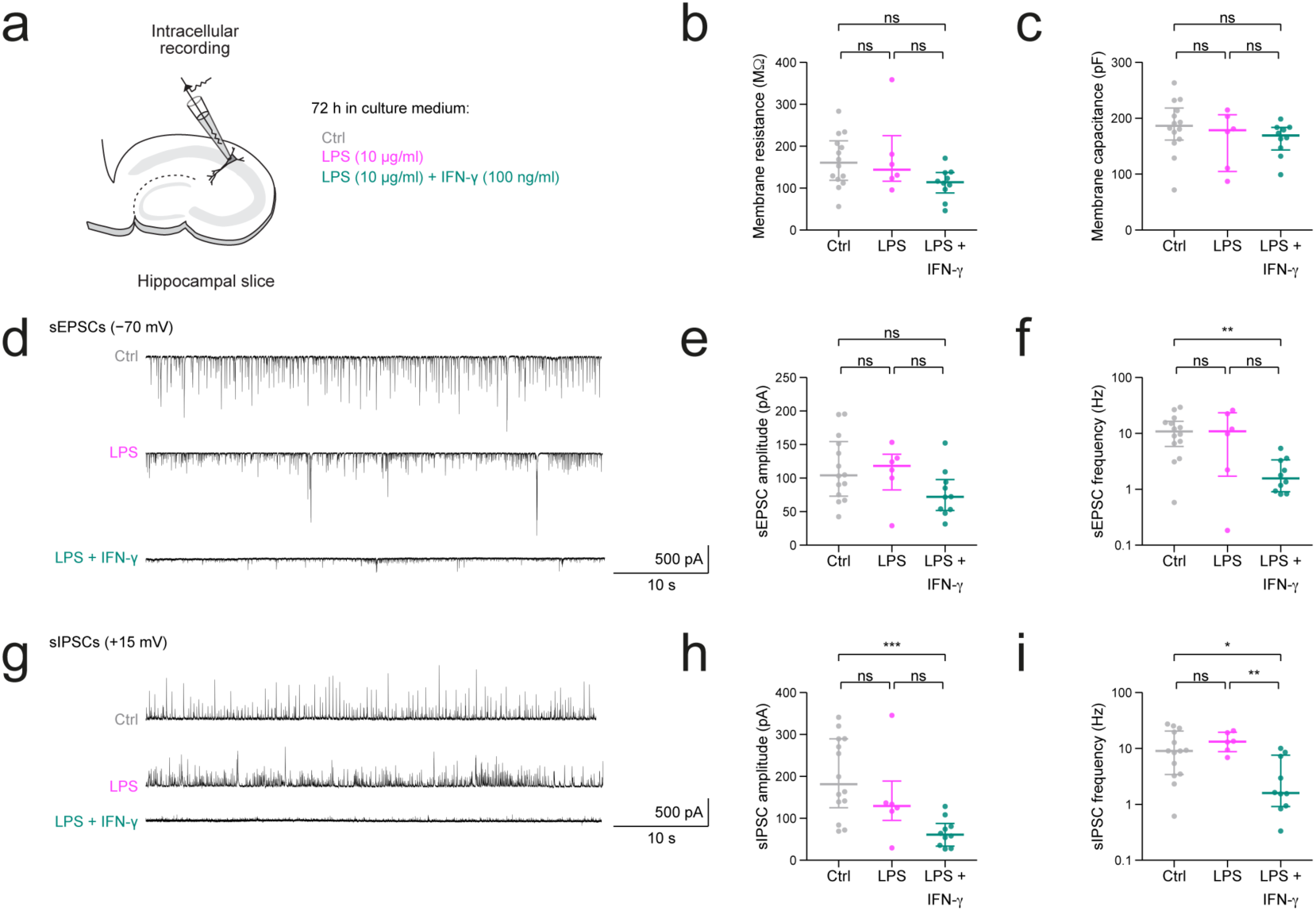
Supplying IFN-γ, absent from the intrinsic innate response, depresses synaptic transmission onto pyramidal neurons. **a** Whole-cell voltage-clamp recordings from CA1 and CA3 pyramidal neurons in slices treated for 72 h from 5 days in vitro (DIV 5) with LPS (10 µg/ml), alone or with IFN-γ (100 ng/ml), and recorded at the end of treatment. **b, c** Membrane resistance (b) and capacitance (c). **d** Spontaneous excitatory postsynaptic currents (sEPSCs) at −70 mV in a control, an LPS-treated and an LPS + IFN-γ-treated neuron: 48 s of each 5-min recording. **e, f** sEPSC amplitude (e) and frequency (f). **g** Spontaneous inhibitory postsynaptic currents (sIPSCs) at +15 mV, shown as in d. **h, i** sIPSC amplitude (h) and frequency (i). In b, c, e, f, h and i, points are neurons from control (grey; n = 14), LPS-treated (magenta; n = 6) and LPS + IFN-γ-treated (teal; n = 10) slices, recorded on four days; lines show median and interquartile range, and frequencies are on a log scale. Brackets show Mann–Whitney tests, Holm-corrected across the three comparisons of each measure: ns, not significant; *P < 0.05; **P < 0.01; ***P < 0.001.

Both treatments evoked a sustained innate response, releasing IL-6 and TNFα throughout the 72 hours, and IFN-γ raised IL-6 a further 1.5–2.4-fold, but not TNFα (Additional file 6). Neither access resistance nor passive membrane properties differed significantly between groups (Fig. 9b,c); membrane resistance, although nominally lower with LPS + IFN-γ than in control neurons (114 and 161 MΩ; uncorrected P = 0.031), did not differ after correction across the three comparisons (P = 0.092).

LPS alone, despite its high concentration and long exposure, had no detectable effect on the frequency or amplitude of spontaneous excitatory or inhibitory postsynaptic currents (sEPSCs, recorded at −70 mV, and sIPSCs, at +15 mV; P ≥ 0.21; Fig. 9d–i). Adding IFN-γ, by contrast, profoundly depressed synaptic transmission. sEPSC frequency fell about sixfold, from a median of 10.8 Hz in control neurons to 1.6 Hz (ratio 0.18, 95% CI 0.09–0.36; P = 0.002; Fig. 9d,f), and sIPSC frequency from 9.0 to 1.6 Hz (P = 0.021), well below that of LPS-treated neurons (P = 0.009; Fig. 9g,i). sIPSC amplitude fell to about a third of control, from 181 to 61 pA (P = 0.0004; Fig. 9h), whereas the smaller fall in sEPSC amplitude was not significant (P = 0.19; Fig. 9e). As action potentials were not blocked, the parallel fall in the frequency of excitatory and inhibitory events is consistent with reduced network activity, a loss of functional synapses or both, whilst the loss of sIPSC amplitude suggests that inhibitory synapses were additionally affected.

Importantly, cell-death stains showed no evidence that the depression of synaptic transmission was associated with increased cell death. After 72 hours, neither treatment increased propidium iodide uptake, caspase-3/7 activity or the staining of nuclei with Hoechst, whereas NMDA with 4-aminopyridine, an excitotoxic positive control, nearly tripled propidium iodide uptake (P = 0.004; Additional file 7). Supplying IFN-γ was therefore sufficient to depress both excitatory and inhibitory synaptic drive onto pyramidal neurons where LPS alone, even at a high concentration over three days, was not. Neurons are thus not intrinsically refractory to inflammation; rather, the brain’s intrinsic innate response appears to lack the signals needed to alter their function.

## Discussion

Here we examined how each hippocampal cell type responds to an isolated innate inflammatory stimulus, and whether neuronal excitability changes as a result. A 24-hour exposure to LPS evoked a robust response concentrated in glia, with astrocytes and microglia accounting for 94% of differentially expressed genes and the four neuronal populations together for only 22, and had no detectable effect on the intrinsic properties of pyramidal neurons or on the propensity of the network to generate seizure-like activity. Supplying IFN-γ, which this response lacked, was by contrast sufficient to depress synaptic transmission onto pyramidal neurons. Our findings agree with cell-type-resolved studies of systemic LPS, in which neurons change far less than glial and vascular cells [70–72], and extend them to a preparation in which the brain’s intrinsic innate response is isolated and its consequences for neuronal function can be measured directly.

The glial response was robust and resembled that of LPS-reactive glia in vivo. Astrocytes combined an interferon programme rich in MHC class I genes, which they shared with microglia and vascular cells, with an NF-κB and IL-6/STAT3 programme that was most pronounced in astrocytes themselves (Fig. 3), and induced *Timp1* selectively (Fig. 4), as they do in LPS-treated mice [36, 73]. Because the LPS- and ischaemia-induced signatures were each enriched through one of these arms (Fig. 3b), we have described these astrocytes by their programmes rather than by either state, as the current consensus recommends [74]. Microglia, the principal sensors of LPS in the brain parenchyma [63], lost homeostatic genes and induced innate immune genes much as they do after systemic LPS (Figs. 5 and 6) [38], and the scale of the astrocytic response, which depends largely on signals relayed from microglia [75], suggests that this relay was intact. The sparing of neurons therefore cannot be attributed to a weak inflammatory stimulus.

Why, then, were neurons spared? First, they are poorly equipped to sense either LPS or the mediators it releases. Neuronal nuclei rarely contained transcripts of the LPS receptor TLR4, the TRP channels through which LPS excites peripheral sensory neurons, or the receptors for the cytokines and chemokines that LPS released, including the type 1 IL-1 receptor through which IL-1β promotes seizures [7], all of which glia or vascular cells carried (Fig. 7f). This is consistent with the expression of TLR4 and CD14 by microglia but not neurons [63], and with the sparse neuronal expression of the IL-1 receptor in vivo [76]. Interneurons did carry transcripts of gp130, through which IL-6 bound to a soluble receptor can signal to cells that lack the membrane-bound receptor [77], but as IL-6 activates STAT3 by either route [78], the lack of significant STAT3 activity in any neuronal population argues against such trans-signalling (Fig. 7g). Neurons did, however, register the interferon arm: they carried transcripts of the type I interferon receptor, their few DEGs were led by interferon-stimulated genes, and in excitatory neurons the interferon-activated transcription factors were active whilst the NF-κB subunits were not (Fig. 7). Yet this signal remained small and did not progress. Unlike glia, neurons did not significantly up-regulate MHC class I genes (Fig. 7a–d), consistent with previous evidence suggesting that activity-dependent signalling negatively regulates interferon-induced MHC class I expression in neurons [79].

Second, neuronal resilience likely reflects what the brain’s intrinsic innate response lacks, and for IFN-γ we tested this directly. IFN-γ, which in vivo comes from peripheral immune cells such as T helper type 1 and natural killer cells [20], was undetectable in our slices. Supplying it converted an innate response that spared synaptic transmission into one that profoundly depressed it: LPS alone, even at 1,000 times our standard concentration and over three days, left spontaneous synaptic currents unchanged, whereas LPS with IFN-γ reduced the frequency of both excitatory and inhibitory currents about sixfold and the amplitude of inhibitory currents by two-thirds (Fig. 9). This mirrors the finding that severe neuronal dysfunction in slice cultures requires IFN-γ as well as TLR4 activation, and is mediated by microglial nitric oxide [20]. Our data point to a similar, indirect route, as neuronal nuclei rarely contained transcripts of *Ifngr1*, the ligand-binding chain of the IFN-γ receptor, which glial and vascular cells, and microglia most often, carried (Fig. 7f). Unlike Papageorgiou and colleagues, however, we detected no cell death (Additional file 7).

The intrinsic response lacked other signals too. IL-1β, the cytokine most firmly linked to inflammation-induced seizures [7], was not significantly released, even when IFN-γ was added (Additional files 1 and 6), although microglia transcribed *Il1b* (Fig. 5). In slice cultures exposed to the same concentration of LPS, a massive release of IL-1β required the additional activation of P2X7 receptors by ATP [80], a second signal that tissue damage, or seizures themselves, could supply in vivo. Many other pro-convulsant actions of inflammation depend on the circulation, through leukocytes adhering to the vasculature [13] or albumin crossing a disrupted blood–brain barrier [81]. Taken together, our findings suggest that the actions of inflammation on neuronal function depend on components outside the brain’s intrinsic innate response, of which adding IFN-γ is sufficient to depress synaptic transmission, directly or through glia. From an evolutionary perspective this is perhaps to be expected: an innate response uncoupled from neuronal function can protect the brain without disturbing its activity, whereas one that by itself disturbed neuronal function would incapacitate the animal with every infection. Clinically, anti-inflammatory therapies for drug-resistant epilepsy [7, 9] might then be most effective when they target these extrinsic components rather than the glial response itself, a possibility still to be tested, not least because IFN-γ depressed inhibitory as well as excitatory transmission.

Because each condition required deep phenotyping, from single-nucleus transcriptomes to patch-clamp and field-potential recordings, our conclusions rest on a single TLR4 stimulus, applied at one concentration and time point to developing tissue that had recently mounted its own inflammatory response to slicing (Additional file 1a). An absence of effect under these conditions cannot exclude slower or synaptic actions, and the interplay between neurons, glia and the periphery is likely to be more complex than any single preparation can fully capture. Future work may leverage the same preparation to test IFN-γ on its own, to identify the cells and mediators through which it acts, for instance by inhibiting nitric oxide synthesis or depleting microglia, to add back other components that the intrinsic response lacks, such as IL-1β or ATP, and to examine human slice cultures, whose glia sense LPS differently from those of rodents [82]. We anticipate that such experiments will help to establish which components of inflammation alter neuronal function, and hence which are worth targeting.

## Conclusions

LPS evoked a robust innate inflammatory response in hippocampal organotypic slice cultures, concentrated in astrocytes and microglia and carrying a prominent interferon signature. Neurons, by contrast, mounted only a restricted transcriptional response, with almost no detectable change in the genes that govern their excitability, and no detectable change in their intrinsic properties or in the propensity of the hippocampal network to generate seizure-like activity. Neurons are nonetheless not refractory to inflammation: supplying IFN-γ, which this intrinsic response lacked, was sufficient to depress excitatory and inhibitory synaptic transmission onto pyramidal neurons, without detectable cell death.

Neuronal resilience therefore likely reflects how poorly neurons are equipped to sense the intrinsic innate response and, above all, what that response lacks. We propose that the actions of inflammation on neuronal function depend on components that lie outside it, such as IFN-γ from peripheral immune cells, a second signal from tissue damage or seizures, or the circulation.

## Declarations

### Ethics approval and consent to participate

All procedures were approved by the Animal Ethics Committee of the Faculty of Health Sciences, University of Cape Town (protocol approvals 018/010, 021/026 and 025/012), and all experiments were performed in accordance with the approved protocols and the South African National Standard for the care and use of animals for scientific purposes (SANS 10386). Consent to participate: not applicable.

### Consent for publication

Not applicable.

### Availability of data and materials

The single-nucleus RNA-sequencing data generated in this study (raw reads, count matrices and nuclei metadata of the four control and four LPS-treated libraries) have been deposited in the Gene Expression Omnibus; the accession code (pending at submission) and a reviewer token will be provided to the editors as soon as GEO issues them. The integration and the differential expression model also included libraries from parallel studies (13 and 10 libraries, respectively; Methods), which will be deposited with those studies. The annotated data can be explored at https://raimondolab.org/innate-inflammation [83], in an interactive browser built with ShinyCell [84]. The results of the differential expression, gene set enrichment and excitability-gene analyses are provided as Additional files 2–4. The per-cell, per-slice and per-sample values behind the electrophysiological, cytokine, cell-death and image-quantification results, and the scripts that produced every figure panel from them, are in the paper’s repository, archived at Zenodo (https://doi.org/10.5281/zenodo.25009913) [85]. Raw electrophysiological recordings and microscope images are available from the corresponding author on request, owing to their size; we expect to respond within about two weeks. This study also analysed publicly available data: the mouse hippocampal reference taxonomy of the Allen Institute [28], MSigDB gene sets [33, 34], published glial gene signatures [35–40], the PROGENy pathway footprints and CollecTRI regulons [49, 50], obtained through OmniPath [46], and the ligand–receptor pairs of the IUPHAR/BPS Guide to PHARMACOLOGY [47].

The code for every analysis from the annotated Seurat object onwards, and for every figure panel, is available at github.com/Raimondo-Lab/innate-inflammation-excitability and archived at Zenodo (https://doi.org/10.5281/zenodo.25009913) [85] under the MIT licence. The repository also holds, as provenance, the scripts for the annotation and filtering of the integrated object and for the extraction of the add-back data, and gives the parameters of the upstream processing (Cell Ranger, CellBender and integration). Until publication, the repository and its Zenodo record are private, and the editors and reviewers can open the record through the link given in the cover letter.

Project name: innate-inflammation-excitability. Project home page: https://github.com/Raimondo-Lab/innate-inflammation-excitability. Archived version: https://doi.org/10.5281/zenodo.25009913 (Zenodo, version 1.0.0). Operating system: platform independent. Programming language: R; the ImageJ macro language and Groovy, run with Fiji, for the image analysis. Other requirements: R 4.3 and the packages recorded in the repository’s renv.lock; Fiji. Licence: MIT. Any restrictions to use by non-academics: none.

## Authors’ contributions

J.V.R. conceived and supervised the study. M.J., C.G.D., D.H. and J.V.R. acquired funding. T.J.S.S., A.d.L., A.N.A., S.K., S.T., H.M. and J.K. prepared the organotypic slice cultures. A.d.L., A.N.A., E.R.H., R.D. and J.V.R. isolated the nuclei for single-nucleus RNA sequencing. T.J.S.S., J.S.S. and J.V.R. prepared the sequencing libraries. T.J.S.S., S.K., H.M., A.G. and J.V.R. analysed the single-nucleus RNA-sequencing data. T.J.S.S., H.M., J.K. and U.H. performed the HCR FISH. A.N.A. and R.D. performed the immunohistochemistry. T.J.S.S. and S.T. performed the whole-cell patch-clamp recordings. S.K. performed the field-potential recordings. T.J.S.S., S.T., H.M., J.K., U.H., R.D. and J.V.R. performed the confocal imaging. T.J.S.S., A.d.L., A.N.A., S.K. and S.T. performed the ELISAs. A.d.L., M.S.S. and J.V.R. performed and analysed the multiplex cytokine assay (Luminex). C.S., N.-J.H., M.J., C.G.D., D.H. and J.V.R. contributed reagents, protocols, analysis tools and expertise. T.J.S.S. and J.V.R. wrote the manuscript. All authors reviewed the manuscript.

## Acknowledgements

We thank members of the Raimondo lab for advice and comments, Hayley Tomes for training in laboratory techniques, Ruvimbo Mishi for training in HCR FISH, and the Africa Microscopy Initiative Imaging Centre (RRID: SCR_025881) for support and assistance with confocal imaging. Computations were performed using facilities provided by the University of Cape Town’s ICTS High Performance Computing team: hpc.uct.ac.za – https://doi.org/10.5281/zenodo.10021612.

## List of abbreviations

4-AP: 4-aminopyridine
aCSF: artificial cerebrospinal fluid
AP-1: activator protein 1
CA1 and CA3: cornu ammonis areas 1 and 3
CCL: C-C motif chemokine ligand
C/EBP: CCAAT/enhancer-binding protein
CI: confidence interval
CP10k: counts per 10,000
CXCL: C-X-C motif chemokine ligand
DAM: disease-associated microglia
DAPI: 4′,6-diamidino-2-phenylindole
DEG: differentially expressed gene
DG: dentate gyrus
DIV: day in vitro
EBSS: Earle’s balanced salt solution
ELISA: enzyme-linked immunosorbent assay
FISH: fluorescence in situ hybridisation
GABA: γ-aminobutyric acid
GO: Gene Ontology
HCN: hyperpolarisation-activated cyclic nucleotide-gated
HCR: hybridisation chain reaction
IBA1: ionised calcium-binding adapter molecule 1
IFN: interferon
IHC: immunohistochemistry
IL: interleukin
IQR: interquartile range
IRF: interferon regulatory factor
IUPHAR/BPS: International Union of Basic and Clinical Pharmacology/British Pharmacological Society
JAK: Janus kinase
KCC2: K⁺–Cl⁻ cotransporter 2
LLOQ: lower limit of quantification
LPS: lipopolysaccharide
MD-2: myeloid differentiation factor 2
MHC: major histocompatibility complex
MMP-3: matrix metalloproteinase 3
MSigDB: Molecular Signatures Database
NES: normalised enrichment score
NeuN: neuronal nuclei
NF-κB: nuclear factor κB
NKCC1: Na⁺–K⁺–2Cl⁻ cotransporter 1
NMDA: N-methyl-D-aspartate
ns: not significant
OPC: oligodendrocyte precursor cell
P: postnatal day
PBS: phosphate-buffered saline
SANS: South African National Standard
SEM: standard error of the mean
sEPSC: spontaneous excitatory postsynaptic current
sIPSC: spontaneous inhibitory postsynaptic current
SLE: seizure-like event
snRNA-seq: single-nucleus RNA sequencing
SSCT: saline–sodium citrate with Tween 20
STAT: signal transducer and activator of transcription
sTNF-R: soluble tumour necrosis factor receptor
TIMP-1: tissue inhibitor of metalloproteinases 1
TLR4: Toll-like receptor 4
TNF: tumour necrosis factor
TRP: transient receptor potential
UMAP: uniform manifold approximation and projection
UMI: unique molecular identifier

## Additional files

**Additional file 1 (.pdf) Cytokine release by hippocampal organotypic slice cultures after slicing and in response to LPS, and the other analytes of the Fig. 1b multiplex assay. a** IL-6 and TNFα in the culture medium over the first six days in vitro, without LPS. The medium of each well (six slices on one insert, 1.2 ml) was collected and replaced every day (n = 10 wells). IL-1β, measured in the same samples, was not detected on any day (not plotted). **b** IL-6 and TNFα in the culture medium after 24 h of exposure to LPS (*Escherichia coli* O127:B8) at the concentrations shown, added on day 6 in vitro (n = 8–16 wells per concentration). In a and b, slices were prepared from mice at postnatal days 7–9, and cytokines were measured by ELISA. Points are wells; lines show the median and interquartile range. Statistics: Kruskal–Wallis test with Dunn’s multiple comparisons test across all pairs of groups; *P < 0.05, **P < 0.01, ***P < 0.001. **c** The other analytes of the multiplex assay, in the culture medium of the control and LPS-treated (10 ng/ml) slices of Fig. 1b (n = 17 samples per condition): MMP-3 and the soluble TNF receptors I and II (sTNF-RI, sTNF-RII), which Fig. 1b does not show, and IL-1α, IL-1β and IFN-γ, which lay below the lower limit of quantification (LLOQ) in every sample and so were not tested (<LLOQ). Points are samples; bars show mean ± SEM. Readings below the range of the assay are plotted at half the LLOQ, and extrapolated readings are kept, including every MMP-3 reading after LPS, which lay above the highest standard, and eight IL-1α readings after LPS, which lay below the LLOQ. Two-sided Wilcoxon rank-sum tests, with Holm correction across the 12 analytes with a quantifiable reading; ****P < 0.0001; ns, not significant.

**Additional file 2 (.xlsx) Differential expression between LPS-treated and control slices in each cell type, and source data for Figure 7f and g**. Results of the pseudobulk differential expression analysis (DESeq2) comparing LPS-treated with control hippocampal organotypic slices (n = 4 libraries per condition), for every gene tested in each of the 11 cell types and in all nuclei pooled (Figs. 4d and 6d), with one sheet per cell type. A gene was tested in a cell type only if it was detected in at least 0.5% of that cell type’s nuclei in one condition and in at least 0.01% in both, and had at least 10 counts in at least four of the eight libraries, both after matching sequencing depth between conditions. For each gene, the sheet gives the mean normalised count, the log2 fold change (without shrinkage) and its standard error, the Wald statistic, the P value and the Benjamini–Hochberg-adjusted P, and the percentage of nuclei in which the gene was detected in each condition, after depth matching and as measured; genes with an adjusted P < 0.05 are marked as differentially expressed. Two further sheets give the source data of Fig. 7f and g: for each gene of Fig. 7f, the percentage of nuclei in which it was detected and its expression in counts per 10,000 in each cell type and condition; and the pathway and transcription factor activities of Fig. 7g. A README sheet describes the model, both gene filters, the depth matching and the analyses of Fig. 7f and g.

**Additional file 3 (.xlsx) Gene set enrichment analysis of the astrocytic and microglial responses to LPS.** Enrichment of functional modules (MSigDB Hallmark and Gene Ontology sets) and of published astrocyte and microglial states among genes ranked by their change with LPS in astrocytes and microglia (Figs. 3b and 5b), with the normalised enrichment score (NES), adjusted P, leading-edge genes and a cameraPR check for each set; a second sheet lists every gene of these sets, as published and as matched to our data. Gene Ontology Biological Process terms enriched among genes up-regulated (NES > 0) or down-regulated (NES < 0) by LPS (Figs. 3d and 5d): all tested genes with an adjusted P were ranked by the sign of the log2 fold change multiplied by −log10 adjusted P, and for each cell type one sheet lists every term with a Benjamini–Hochberg-adjusted P < 0.05, with its NES, adjusted P, GeneRatio and core-enrichment genes; the 15 terms shown in each of Figs. 3d and 5d are marked, and terms whose gene sets are identical among the ranked genes are identified. A further sheet for each cell type gives a non-redundant selection of the terms enriched among up-regulated genes. A README sheet describes the analyses.

**Additional file 4 (.xlsx) Genes that shape neuronal excitability: their selection, and their differential expression in four neuronal cell types. Genes encoding ion channels,** transporters and neurotransmitter receptors were assembled by keyword search of gene descriptions, with 12 genes added by name (536 genes in all), and each was reviewed against a single rule: a gene was retained only if its product is an ion channel, a transporter or a receptor, or an auxiliary subunit of one. One sheet lists the 407 retained genes, with the results of the pseudobulk comparison of LPS-treated and control slices in excitatory neurons, dentate granule cells, Cajal–Retzius cells and inhibitory interneurons: whether each gene was tested in each cell type and, where it was, its log2 fold change with 95% confidence interval, its adjusted P and the percentage of nuclei in which it was detected (depth-matched). The genes shown in Fig. 7e are marked. A second sheet lists the 129 removed genes, each with the reason for its removal. A README sheet summarises the review, the number of genes tested in each neuronal type, and how large a change the data exclude.

**Additional file 5 (.pdf) Access resistance, maximum potassium current and the size of each electrophysiological effect of LPS. a, b** Access resistance (a) and maximum potassium current (b) of CA1 and CA3 pyramidal neurons in control (grey; n = 17) and LPS-treated (magenta; n = 20) slices. Points are neurons; lines show mean ± SEM; ns, not significant (a, Mann–Whitney test, P = 0.66; b, Student’s t test, P = 0.82). **c** The effect of LPS on each electrophysiological measure of Fig. 8 and of a and b, with its 95% confidence interval: the difference in means (Student’s t test) or the Hodges–Lehmann shift (Mann–Whitney test), in the units of the measure and as a percentage of the control mean or median; for the proportion of slices with seizure-like events at baseline, the odds ratio (Fisher’s exact test); and for the ratio of 1–40 Hz power after Mg²⁺ removal to baseline, the ratio between conditions.

**Additional file 6 (.pdf) Cytokine release in the add-back experiment.** IL-6 (a), TNFα (b), IL-10 (c) and IL-1β (d) in the culture medium 24, 48 and 72 h after the addition of LPS (10 µg/ml; magenta), LPS with IFN-γ (100 ng/ml; teal), NMDA (5 µM) with 4-aminopyridine (4-AP; 100 µM; dark grey) or medium alone (control; light grey), in the wells whose slices were stained for cell death (Additional file 7). Points are wells (n = 6); open points are readings at the lowest standard of the assay, which stand for lower values; lines show median and interquartile range; log scale. Brackets show Mann–Whitney tests of LPS and LPS + IFN-γ against control and against each other at each time, Holm-corrected across the nine tests of each cytokine; only significant comparisons are marked (*P < 0.05). IL-10 and IL-1β were at or close to the lowest standard in every group.

**Additional file 7 (.pdf) Cell death in the add-back experiment.** Propidium iodide (a), which enters cells whose membranes have broken down, caspase-3/7 (b), a marker of apoptosis, and Hoechst (c), which stains all nuclei: fluorescence per area, after background subtraction, of slices treated for 72 h with medium alone (control; n = 15), LPS (10 µg/ml; n = 13), LPS with IFN-γ (100 ng/ml; n = 12), or NMDA (5 µM) with 4-aminopyridine (4-AP; 100 µM; n = 12) as an excitotoxic positive control. Slices from two experiments were pooled (filled points, November 2020; open points, March 2021). Lines show median and interquartile range. Brackets show Mann–Whitney tests, Holm-corrected across the four comparisons of each stain: ns, not significant; **P < 0.01. An earlier experiment, performed before the staining protocol was settled and not included here (9 control, 5 LPS and 6 LPS + IFN-γ slices), showed more caspase-3/7 staining after LPS, and less Hoechst staining after LPS and LPS + IFN-γ, than in controls, as analysed at the time.

