## Additional file 1 for "Brain-intrinsic innate inflammation engages glia but spares neuronal excitability"

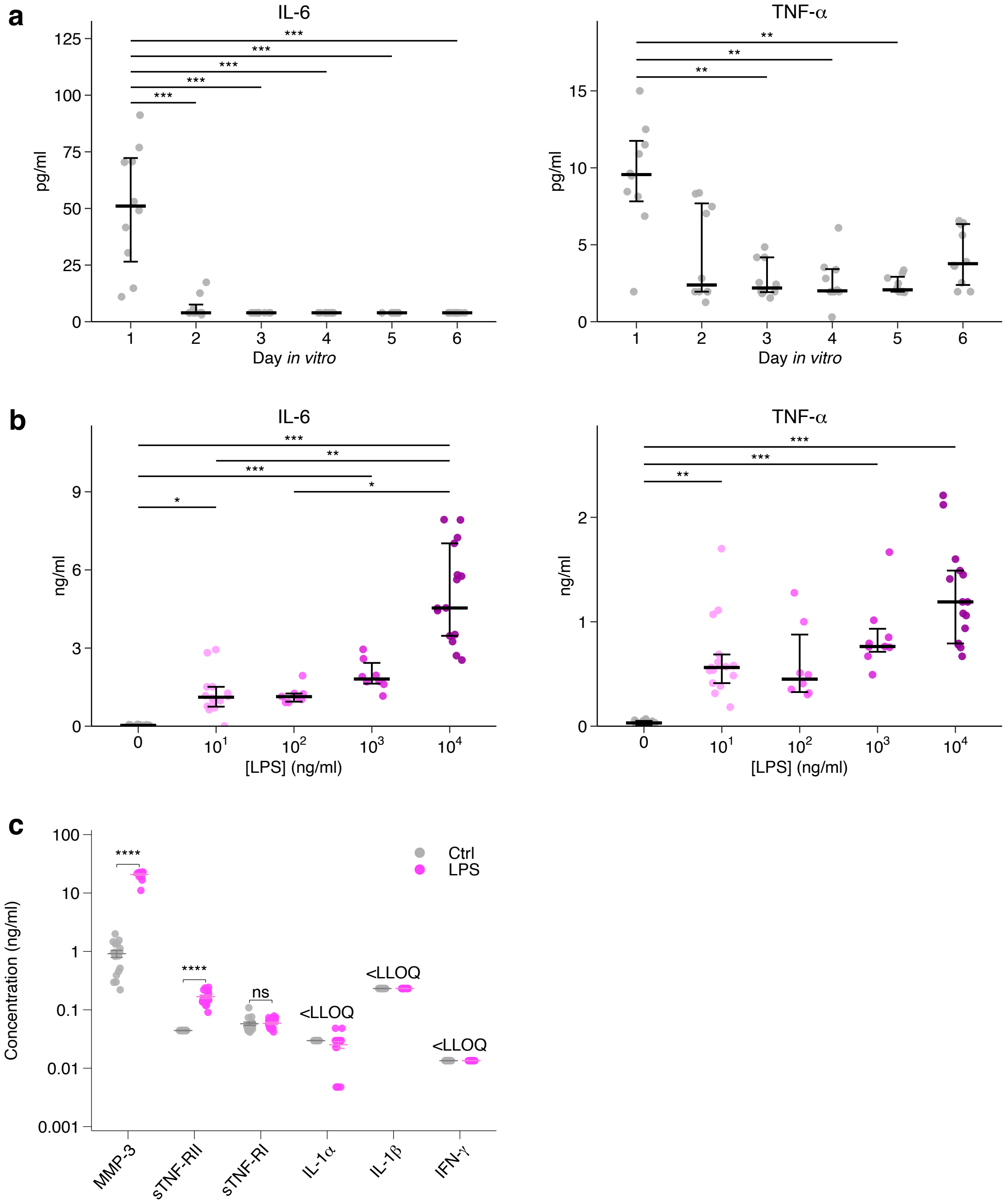


**Additional file 1. Cytokine release by hippocampal organotypic slice cultures after slicing and in response to LPS, and the other analytes of the Fig. 1b multiplex assay.**

**a** IL-6 and TNFα in the culture medium over the first six days in vitro, without LPS. The medium of each well (six slices on one insert, 1.2 ml) was collected and replaced every day (n = 10 wells). IL-1β, measured in the same samples, was not detected on any day (not plotted). **b** IL-6 and TNFα in the culture medium after 24 h of exposure to LPS (*Escherichia coli* O127:B8) at the concentrations shown, added on day 6 in vitro (n = 8–16 wells per concentration). In a and b, slices were prepared from mice at postnatal days 7–9, and cytokines were measured by ELISA. Points are wells; lines show the median and interquartile range. Statistics: Kruskal–Wallis test with Dunn's multiple comparisons test across all pairs of groups; *$P < 0.05$, **$P < 0.01$, ***$P < 0.001$. **c** The other analytes of the multiplex assay, in the culture medium of the control and LPS-treated (10 ng/ml) slices of Fig. 1b (n = 17 samples per condition): MMP-3 and the soluble TNF receptors I and II (sTNF-RI, sTNF-RII), which Fig. 1b does not show, and IL-1α, IL-1β and IFN-γ, which lay below the lower limit of quantification (LLOQ) in every sample and so were not tested (<LLOQ). Points are samples; bars show mean ± SEM. Readings below the range of the assay are plotted at half the LLOQ, and extrapolated readings are kept, including every MMP-3 reading after LPS, which lay above the highest standard, and eight IL-1α readings after LPS, which lay below the LLOQ. Two-sided Wilcoxon rank-sum tests, with Holm correction across the 12 analytes with a quantifiable reading; ****$P < 0.0001$; ns, not significant.
