## Additional file 7 for "Brain-intrinsic innate inflammation engages glia but spares neuronal excitability"

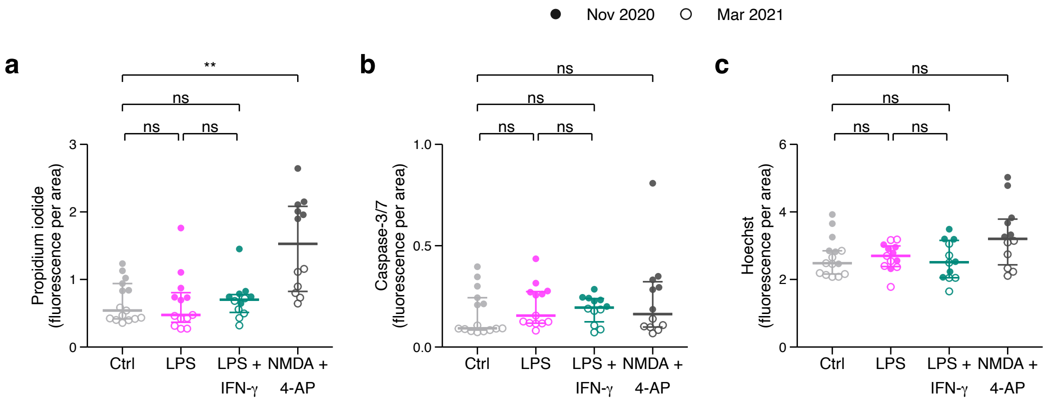


**Additional file 7. Cell death in the add-back experiment.**

Propidium iodide (a), which enters cells whose membranes have broken down, caspase-3/7 (b), a marker of apoptosis, and Hoechst (c), which stains all nuclei: fluorescence per area, after background subtraction, of slices treated for 72 h with medium alone (control; $n = 15$), LPS (10 µg/ml; $n = 13$), LPS with IFN-γ (100 ng/ml; $n = 12$), or NMDA (5 µM) with 4-aminopyridine (4-AP; 100 µM; $n = 12$) as an excitotoxic positive control. Slices from two experiments were pooled (filled points, November 2020; open points, March 2021). Lines show median and interquartile range. Brackets show Mann–Whitney tests, Holm-corrected across the four comparisons of each stain: ns, not significant; **$P < 0.01$. An earlier experiment, performed before the staining protocol was settled and not included here (9 control, 5 LPS and 6 LPS + IFN-γ slices), showed more caspase-3/7 staining after LPS, and less Hoechst staining after LPS and LPS + IFN-γ, than in controls, as analysed at the time.
