## Additional file 6 for "Brain-intrinsic innate inflammation engages glia but spares neuronal excitability"

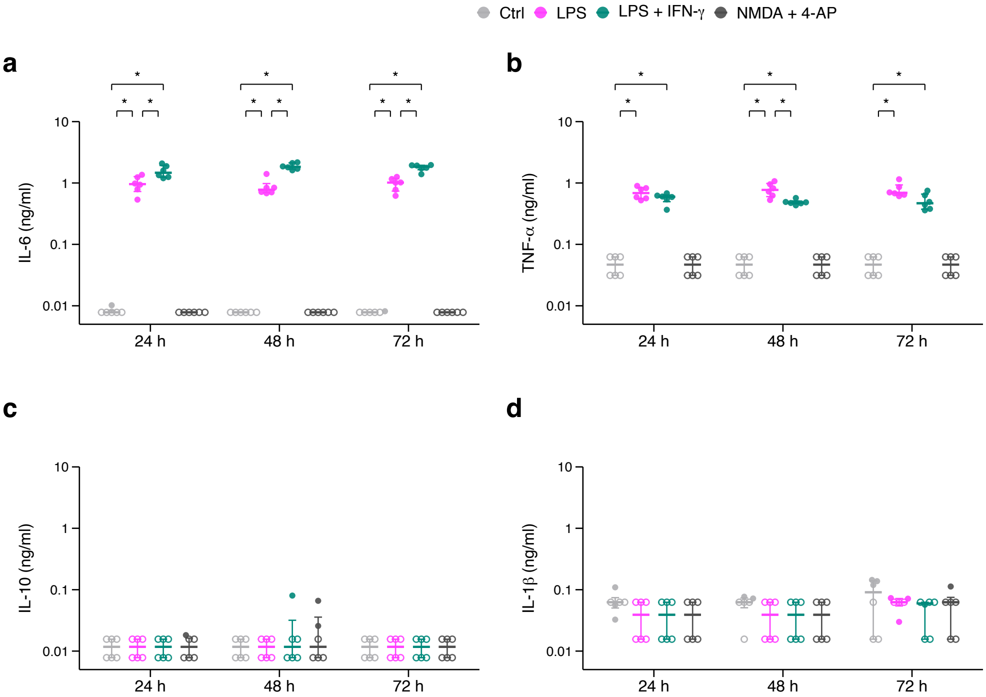


**Additional file 6. Cytokine release in the add-back experiment.**

IL-6 (a), TNFα (b), IL-10 (c) and IL-1β (d) in the culture medium 24, 48 and 72 h after the addition of LPS (10 µg/ml; magenta), LPS with IFN-γ (100 ng/ml; teal), NMDA (5 µM) with 4-aminopyridine (4-AP; 100 µM; dark grey) or medium alone (control; light grey), in the wells whose slices were stained for cell death (Additional file 7). Points are wells ($n = 6$); open points are readings at the lowest standard of the assay, which stand for lower values; lines show median and interquartile range; log scale. Brackets show Mann–Whitney tests of LPS and LPS + IFN-γ against control and against each other at each time, Holm-corrected across the nine tests of each cytokine; only significant comparisons are marked (*$P < 0.05$). IL-10 and IL-1β were at or close to the lowest standard in every group.
