## Additional file 5 for "Brain-intrinsic innate inflammation engages glia but spares neuronal excitability"

**a** **b**

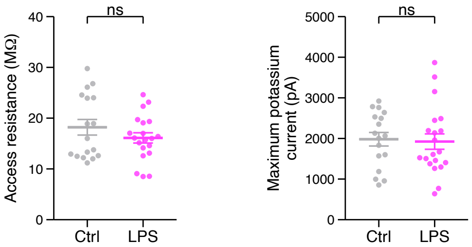


**c**

| Panel | Measure | n | Test | LPS – control (95% CI) | % of control (95% CI) |
|---|---|---|---|---|---|
| *Whole-cell patch clamp* | | | | | |
| 8b | Membrane resistance (MΩ) | 17, 20 | Student’s t | −33.9 (−65.7 to −2.2) | −21 (−40 to −1) |
| 8c | Membrane capacitance (pF) | 17, 20 | Student’s t | +0.6 (−27.9 to +29.1) | 0 (−16 to +17) |
| 8e | Resting membrane potential (mV) | 17, 20 | Student’s t | +2.6 (−2.2 to +7.4) | |
| 8f | Spike threshold (mV) | 17, 20 | Student’s t | +2.1 (−1.9 to +6.0) | |
| 8g | Rheobase (pA) | 17, 20 | Mann–Whitney | −22.1 (−64.5 to +17.8) | −16 (−46 to +13) |
| 8h | Maximum firing rate in 500 ms (Hz) | 17, 20 | Mann–Whitney | +4.0 (−2.0 to +12.0) | +40 (−20 to +120) |
| 8j | Maximum sodium current (pA) | 17, 20 | Student’s t | −19 (−1,186 to +1,149) | 0 (−19 to +18) |
| a | Access resistance (MΩ) | 17, 20 | Mann–Whitney | −1.6 (−6.3 to +2.8) | −10 (−39 to +18) |
| b | Maximum potassium current (pA) | 17, 20 | Student’s t | −58 (−580 to +464) | −3 (−29 to +23) |
| *Field potentials* | | | | | |
| 8m | Slices with SLEs at baseline | 14, 19 | Fisher’s exact | odds ratio 0.15 (0.003 to 1.76) | |
| 8n | Time to first SLE (s) | 8, 18 | Student’s t | +139 (−34 to +312) | +43 (−11 to +96) |
| 8o | 1–40 Hz power, 0 $Mg^{2+}$/baseline | 9, 17 | Mann–Whitney | ratio 2.01 (0.34 to 10.5) | |

Panel: the panel of Fig. 8, or of this file (a, b). n: control, LPS; neurons for patch clamp and slices for field potentials.

LPS – control: the difference between conditions, in the units of the measure, with its 95% confidence interval: the difference in means where Student’s t-test was used, and the Hodges–Lehmann shift where the Mann–Whitney test was used. For slices with SLEs at baseline, the conditional maximum-likelihood odds ratio of Fisher’s exact test; for the power ratio, the Hodges–Lehmann shift of the log-transformed ratios, expressed as a ratio between conditions (both LPS relative to control).

% of control: the difference as a percentage of the control mean (Student’s t-test) or median (Mann–Whitney test). For the resting membrane potential and spike threshold, the difference in mV is given.

SLE, seizure-like event.

### Additional file 5. Access resistance, maximum potassium current and the size of each electrophysiological effect of LPS.

**a, b** Access resistance (a) and maximum potassium current (b) of CA1 and CA3 pyramidal neurons in control (grey; $n = 17$) and LPS-treated (magenta; $n = 20$) slices. Points are neurons; lines show mean ± SEM; ns, not significant (a, Mann–Whitney test, $P = 0.66$; b, Student's t test, $P = 0.82$). **c** The effect of LPS on each electrophysiological measure of Fig. 8 and of a and b, with its 95% confidence interval: the difference in means (Student's t test) or the Hodges–Lehmann shift (Mann–Whitney test), in the units of the measure and as a percentage of the control mean or median; for the proportion of slices with seizure-like events at baseline, the odds ratio (Fisher's exact test); and for the ratio of 1–40 Hz power after $Mg^{2+}$ removal to baseline, the ratio between conditions.
